# Genome-wide screens reveal how differentiation transitions from a reversible to irreversible state

**DOI:** 10.64898/2026.12.24.776660

**Authors:** Yimiao Qu, Karina Smolyar, Jun Jiang, Dong-Yuan Chen, Reuben A. Saunders, Wendy Wenderski, Katie Schaukowitch, Zhibo Zhang, Sijie Chen, Julia Joung, Ella S. Kim, Yoon Seok Kim, Roel Nusse, Magdalena Zernicka-Goetz, Gerald R. Crabtree, Jonathan S. Weissman, Kyle M. Loh

## Abstract

In biology, many processes are initially reversible, but later become irreversible^1^. This is exemplified by stem cell differentiation into downstream cells. Differentiation is often initially reversible, but then becomes largely irreversible; these phases are respectively termed specification and commitment^2–5^. This transition enables the developmental arrow of time to flow forward. Irreversible lineage commitment safeguards cellular identity, and its erosion enables cancer cells to adopt aberrant identities^6^. To illuminate how reversibility transitions into irreversibility, we created an *in vitro* human pluripotent stem cell differentiation model wherein ectoderm specification was initially reversible, but subsequently commitment ensued. Genome-wide CRISPRi screening and mechanistic studies revealed that Polycomb Repressive Complex 2.2 (PRC2.2) and BAF are critical for irreversible lineage commitment, but dispensable for initial ectoderm specification. Disrupting these complexes impairs commitment, such that ectoderm inappropriately reacquires pluripotency when challenged with pluripotency medium, regaining the ability to generate other germ layers. It was surprising that PRC2.2 and BAF cooperate to stabilize cellular identity, given the prevailing model that Polycomb and BAF antagonize one another^7–11^. However, we discovered that BAF physically associates with PRC2.2, but not PRC2.1. During commitment, BAF acutely promotes PRC2.2 recruitment to silence pluripotency genes and stabilize ectoderm identity. Acutely inhibiting these complexes in cultured mouse embryos likewise impairs ectoderm commitment. We highlight important functional differences between PRC2.1 and PRC2.2, and challenge the prevailing model of Polycomb–BAF antagonism. Our discovery that BAF disruption reopens earlier developmental programs may provide insight into the ∼20% of human cancers that harbor mutations in BAF complex subunits^12^. Our approach reveals commitment mechanisms that stabilize cellular identity after specification, and is generalizable to discover what flips the switch from reversibility to irreversibility in other biological processes.

---

Stem cell differentiation often entails an initially reversible “specification” phase, followed by a more stable phase termed “commitment” or “determination”^2–5^. In the developmental biology parlance, “reversible” and “irreversible” are defined operationally. Specified cells can still alter their fate when exposed to a different environment—for example, when transplanted to another region of the embryo or exposed to alternative extracellular signals—thus revealing that specified cells are still plastic, and can adopt alternative identities^2–5^. By contrast, committed cells maintain their identity even when challenged with alternative conditions^2–5^.

The decisive transition from reversibility to irreversibility during differentiation has long fascinated developmental and stem cell biologists. Downregulation of cell-surface receptors^13,14^, silencing of progenitor genes at the chromatin level^15–17^, inability of progenitor TFs to access their genomic targets^18,19^, and positive feedback of differentiation TFs^20–22^ have all been invoked as mechanisms that consolidate lineage commitment. However, what is the full range of mechanisms that “lock in” cellular identity to enforce irreversible lineage commitment at each lineage transition?

Commitment is defined functionally and thus cannot readily be measured by observing the present identity of a cell^5^. The single-cell RNA-sequencing (scRNAseq) revolution has described the developmental diversity of cell-types in unprecedented detail^23^, but does not functionally distinguish whether these cells are specified or committed. To ascertain commitment, one challenges a differentiating cell with various alternative conditions to ask when, along its journey, it relinquishes the ability to adopt alternative cell fates (i.e., to dedifferentiate or transdifferentiate)^5^. Commitment has been classically tested through transplantation and explant studies across diverse model systems, including early sea urchin^24–26^, frog^27^, and mouse embryos^28–30^, and later-stage mouse neural^31–33^, blood^4,13^, intestinal^34,35^, and sperm^36^ progenitors. These landmark studies functionally demonstrated lineage commitment by challenging cells with various experimental conditions. However, they often employed scarce and transient cell populations *in vivo*, thus complicating genome-wide functional screens to discover the causal factors that drive lineage commitment.

Here we differentiated human pluripotent stem cells (hPSCs) into downstream cells, in this case ectoderm^37^, and then challenged these cells with various extracellular conditions to assess their commitment in the face of these challenges^38–41^. Exploiting the ability to generate billions of cells of *in vitro*, we applied genome-wide CRISPR interference (CRISPRi) screening^42^ to systematically discover genes that are critical for stable lineage commitment, but largely dispensable for the preceding specification step. Our approach thus reveals commitment regulators that *stabilize* cell identity, distinct from past screens that primarily evaluated the *acquisition* of cell identity, namely lineage specification^43–49^, during PSC differentiation.

We revealed that components of the Polycomb Repressive Complex 2.2 (PRC2.2) and BAF complexes were critical for irreversible lineage commitment, but dispensable for initial specification. PRC2.2- or BAF-deficient ectoderm express ectoderm markers, but spuriously regain pluripotency when exposed to pluripotency culture medium. PRC2.2 deposits the repressive histone mark H3K27me3^50–59^, whereas BAF repositions nucleosomes^10,60–72^. It was surprising that PRC2.2 and BAF cooperated to stabilize cell identity, since they are thought to respectively repress^50–59^ or activate^10,60–72^ transcription. In fact, Polycomb and BAF are widely believed to antagonize one another^7–11^. We unveil a mechanism that may help reconcile this apparent contradiction. BAF physically associates with PRC2.2, and promotes its access to pluripotency gene loci, where PRC2.2 deposits repressive histone mark H3K27me3, erecting an epigenetic barrier to reactivation. Key differences between two variant forms of PRC2 emerged: PRC2.2 is dynamically targeted to silence genes during differentiation, whereas PRC2.1 localization is more static. Broadly speaking, genome-wide CRISPRi screening represents a general strategy to discover what makes differentiation irreversible across diverse lineages. Additionally, ∼20% of human cancers harbor mutations in BAF complex subunits^12^, and our results suggest that compromised lineage commitment may be at the root of their unnatural plasticity.

## Ectoderm induction is initially reversible, and later becomes largely irreversible, *in vitro*

In this study, we explore lineage commitment in the context of the definitive ectoderm germ layer, which arises during gastrulation *in vivo*^73–77^ and forms the future brain, neural crest, and skin^37,78^. We developed a method to convert hPSCs into nearly-pure SOX2+ NANOG- definitive ectoderm^37^, which provides an experimental venue to ask when cells become committed and relinquish the ability to de-differentiate.

When does commitment occur during human definitive ectoderm induction *in vitro*? First, hPSCs were subjected to ectoderm differentiation by simultaneously inhibiting BMP, FGF/ERK, TGFβ, and WNT^37^ (**Fig. 1a**, **Extended Data Fig. 1a**). This ectoderm differentiation system is rapid and efficient, and extinguishes the pluripotency transcription factor NANOG^37^, whose loss is a hallmark of ectoderm identity *in vivo*^37,79–84^ (**Extended Data Fig. 1b-f**). The resultant definitive ectoderm cells can generate both neural and non-neural ectoderm, attesting to their functionality^37^. After various durations of ectoderm induction, we removed ectoderm-inducing signals and challenged cells with pluripotency culture media mTeSR, which contains TGFβ and FGF ligands^85^ that promote *NANOG* expression^82,86–88^ (**Fig. 1a**, **Extended Data Fig. 1a**).

**Figure 1.**
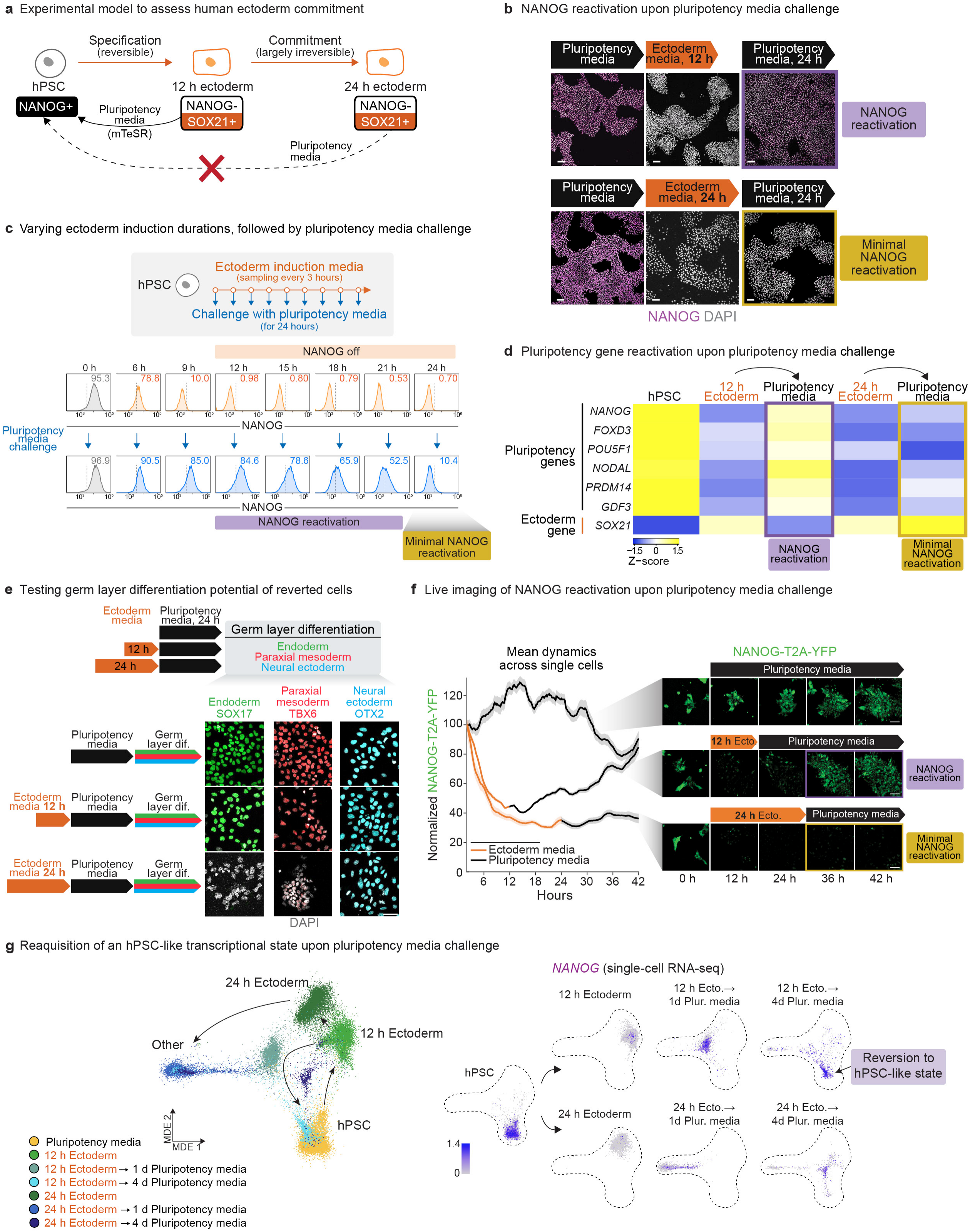
Experimental model of human ectoderm specification and commitment. (a) Schematic of ectoderm induction-reversion assay. hPSCs were exposed to ectoderm-inducing media for varying durations and then challenged with pluripotency media mTeSR. (b) Immunofluorescence images of H1 hPSCs exposed to ectoderm-inducing media for 12 or 24 h and then challenged with pluripotency media for 24 h. Scale bar: 100 μm. N = 2 biological replicates. (c) Intracellular flow cytometry of H1 hPSCs exposed to ectoderm-inducing media for varying durations and then challenged with pluripotency media for 24 h. Percentage of NANOG⁺ cells is shown. N = 2 biological replicates. (d) Bulk RNA-seq of H1 hPSCs exposed to ectoderm-inducing media for 12 or 24 h, and then challenged with pluripotency medium for 24 h. Heatmap shows mean gene expression levels of selected markers, displayed as per-gene z-scores. N = 2 biological replicates. (e) Immunofluorescence images of H1 hPSCs exposed to ectoderm-inducing media for 12 or 24 h, challenged with pluripotency media for 24 h, and finally treated with definitive endoderm-, paraxial mesoderm-, or anterior neural ectoderm-inducing media for 48 hrs. As positive controls, H1 hPSCs were directly treated with endoderm-, paraxial mesoderm-, or anterior neural ectoderm-inducing media. Scale bar: 10 μm. N = 2 biological replicates. (f) Live imaging of H9 *NANOG-T2A-YFP; CMV-H2B-miRFP670nano3* hPSCs. Averaged single-cell trajectories (left) and representative images (right) are shown for hPSCs (N = 69) and hPSCs exposed to ectoderm-inducing media for 12 h (N = 246) or 24 h (N = 37) and then challenged with pluripotency media. Images were acquired every 10 min. Shading indicates standard error of the mean (SEM). Scale bar: 500 μm. (g) scRNA-seq of H1 hPSCs exposed to ectoderm-inducing media for 12 or 24 h, and then challenged with pluripotency medium for 1 or 4 d. Visualization was performed using the Minimum-Distortion Embedding (MDE) algorithm^143^. Left: cell populations projected in a common MDE space and colored by condition. Right: the same embedding coordinates are shown for each indicated condition, with cells colored by *NANOG* mRNA expression. N = 1 biological replicate.

To define when ectoderm induction is reversible, we initially tracked NANOG expression. Within 12 hours of ectoderm induction, NANOG protein and mRNA decreased to essentially undetectable levels, as shown by flow cytometry and transcriptomics, respectively; fewer than 1% of cells expressed NANOG protein (**Fig. 1b-d, Extended Data Fig. 1c-d**). Strikingly, >75% of 12-hour ectoderm cells efficiently reactivated NANOG when exposed to pluripotency media (**Fig. 1b-d**, **Extended Data Fig. 1f-h**). To summarize, at 12 hours of ectoderm differentiation, *NANOG* is reversibly repressed; it is not transcribed but nevertheless can be reactivated by TGFβ and FGF. 12-hour ectoderm cells treated with pluripotency media downregulated ectoderm genes and were functionally pluripotent, capable of subsequent endoderm^40^, mesoderm^89^, and ectoderm^37^ differentiation (**Fig. 1e, Extended Data Fig. 1i**). Live imaging of *NANOG-T2A-YFP* knock-in reporter hPSCs^90^ confirmed that most 12-hour ectoderm cells turned off NANOG, yet re-expressed it upon pluripotency media re-exposure (**Fig. 1f, Extended Data Fig. 1j**). This live imaging confirms that the observed reversion is not attributable to incomplete NANOG downregulation, but rather reflects de-differentiation of NANOG- cells to NANOG+ cells. Comprehensive scRNAseq analysis of cellular identity likewise confirmed that, at the transcriptome-wide level, 12-hour ectoderm cells exited pluripotency but could regain it upon pluripotency media treatment (**Fig. 1g**). This thus defines an early time window of reversible ectoderm specification, which can be undone by extracellular signals within pluripotency media.

In contrast, 24-hour ectoderm cells challenged with pluripotency media largely failed to reactivate NANOG expression, as shown by gene expression, protein staining, and live imaging (**Fig. 1b-d**, **Fig. 1f-g, Extended Data Fig. 1f-h, Extended Data Fig. 1j**). The observed patterns extended beyond *NANOG* to other pluripotency genes (*OCT4/POU5F1*^91,92^, *FOXD3*^83,93^ and *NODAL*^88^), while ectodermal markers (including *SOX21*^94,95^) showed reciprocal expression patterns (**Fig. 1d, Extended Data Fig. 1h**). Additionally, 24-hour ectoderm cells treated with pluripotency media failed to differentiate into endoderm or mesoderm, suggesting that they are not functionally pluripotent (**Fig. 1e, Extended Data Fig. 1i**). This assay experimentally defines 24-hour ectoderm cells as committed, as they have largely relinquished the ability to regain pluripotency in response to extracellular signals in pluripotency media.

How do 24-hour ectoderm cells resist the extracellular signals present in pluripotency media? A simple explanation would be a failure to transduce TGFβ and FGF signaling, which are critical for *NANOG* expression^82,86–88^. However, 24-hour ectoderm could still transduce TGFβ and FGF signaling (**Extended Data Fig. 1k-l**) but still resisted reversion to a pluripotent state, implying a cell-intrinsic change. These observations define two phases during ectoderm differentiation: reversible specification (0-12 hours), followed by largely irreversible lineage commitment (12-24 hours) wherein cell-intrinsic changes enforce lineage stability. These temporal kinetics of specification and commitment were also conserved in a second hPSC line (**Extended Data Fig. 1m**).

## Genome-wide CRISPRi screening reveals that PRC2.2 and BAF drive ectoderm commitment

To systematically identify genes required for ectoderm commitment, we performed a genome-wide CRISPRi screen. hPSCs expressing the CRISPRi machinery (ZIM3 KRAB-dCas9-mCherry^96^) were transduced with a genome-wide sgRNA library^97^, differentiated into ectoderm for 24 hours, and then challenged with pluripotency medium (**Fig. 2a**, **Extended Data Fig. 2a**). NANOG+ “revertant” cells (i.e., those that failed ectoderm commitment) and NANOG- cells (i.e., those that remained ectoderm committed) were then isolated. sgRNAs enriched in NANOG+ “revertant” cells presumably target genes required for ectoderm commitment; these included genes involved in chromatin regulation, vesicle fusion, and other processes (**Fig. 2b**, **Supplementary Data Table 1**). To define ectoderm commitment regulators, we deprioritized genes required for ectoderm specification, because commitment cannot be assayed if specification did not occur. Given how chromatin shapes cell fate, we focused on subunits of the PRC2.2 complex (*JARID2*) and BAF complex (*SMARCC1/BAF155* and *SMARCE1/BAF57*) as candidate ectoderm commitment regulators (**Fig. 2c, Extended Data Fig. 2b**).

**Figure 2.**
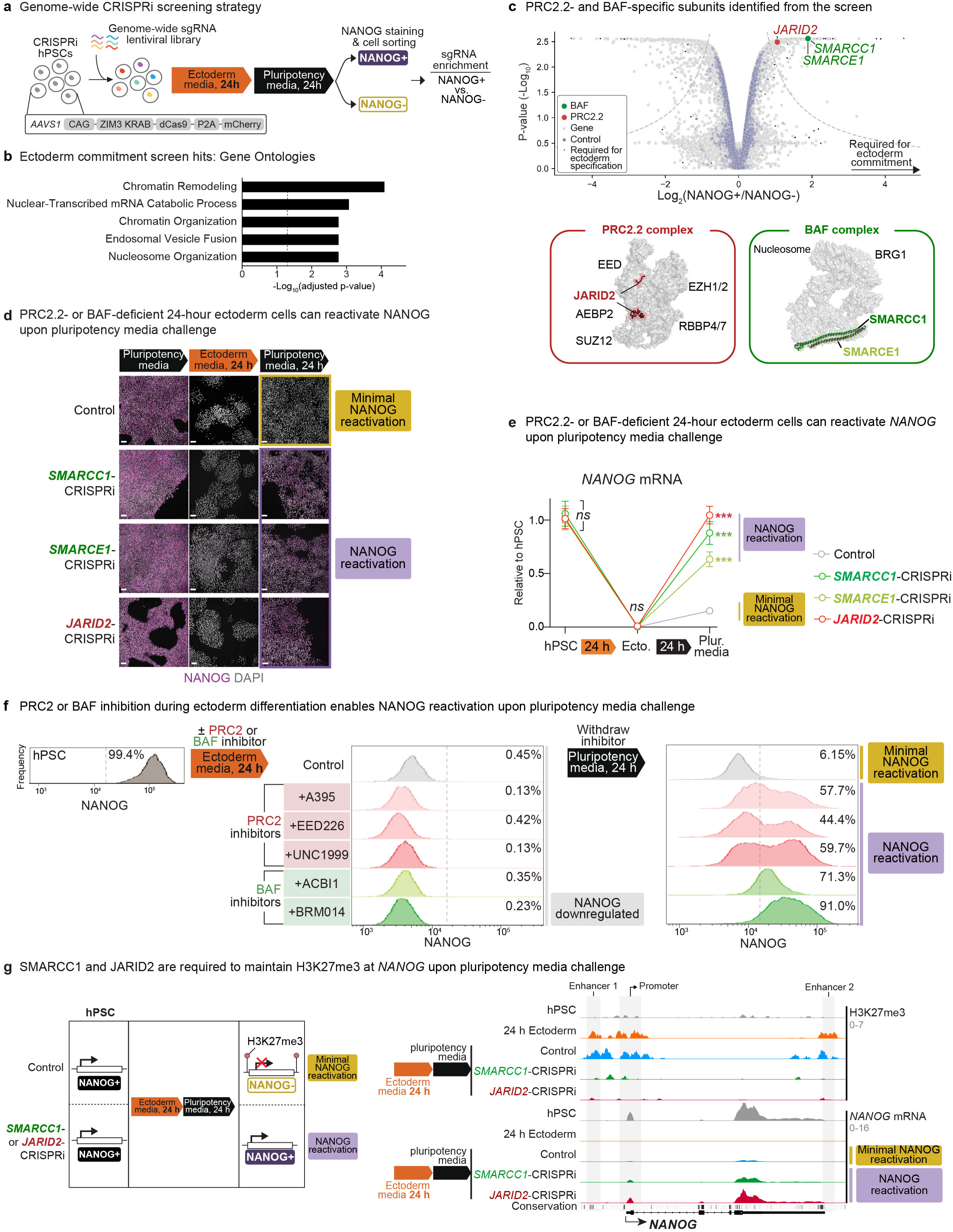
Genome-wide CRISPRi screening reveals that PRC2.2 and BAF subunits are critical for human ectoderm commitment. (a) Genome-wide CRISPRi screening strategy. (b) Gene ontology (GO) enrichment analysis of genes identified in the ectoderm commitment screen. The five most significantly enriched GO biological process terms are shown. The dashed vertical line indicates the significance threshold (adjusted *P*=0.05). (c) Top: Volcano plot of sgRNA enrichment in FACS-isolated NANOG+ versus NANOG- populations isolated from the genome-wide CRISPRi screen. Only genes that are not essential for cell survival, as defined using the DepMap Public 25Q3 CRISPR screen dataset^144^, are shown. Bottom: Cryo-EM densities of PRC2.2 and BAF complexes; data from PDB 6C24 and 9A0K, respectively^129,145^. (d) Immunofluorescence images of H1 *JARID2*-CRISPRi, *SMARCC1*-CRISPRi, *SMARCE1*-CRISPRi, or control-CRISPRi hPSCs exposed to ectoderm-inducing media for 24 h and then challenged with pluripotency media for 24 h. Scale bar: 100 μm. N = 2 biological replicates. (e) Quantitative PCR of H1 *JARID2*-CRISPRi, *SMARCC1*-CRISPRi, *SMARCE1*-CRISPRi, or control-CRISPRi hPSCs exposed to ectoderm-inducing media for 24 h and then challenged with pluripotency media for 24 h. Data depict mean ± standard deviation (SD). N = 2 biological replicates. (f) Intracellular flow cytometry of H1 hPSCs exposed to ectoderm-inducing media for 24 h in the presence or absence of pharmacological PRC2 or BAF inhibitors, and then challenged with pluripotency media for 24 h in the absence of these inhibitors. N = 2 biological replicates. (g) H3K27me3 CUT&RUN and bulk RNA-seq of H1 *JARID2*-, *SMARCC1*-, or control CRISPRi cells exposed to ectoderm-inducing media for 24 h and then challenged with pluripotency media for 24 h. Locations of *NANOG* promoter and enhancer elements are annotated^107^. N = 2 biological replicates. *n.s., not significant (p ≥ 0.05); *p < 0.05, **p < 0.01, and ***p < 0.001*

By way of introduction, PRC2 *represses* transcription and deposits the histone modification H3K27me3^50–59^. Two closely related PRC2 complexes exist, PRC2.1 and PRC2.2, which both share the core H3K27 methyltransferase machinery, but harbor distinct accessory subunits^98–100^, as described further below. BAF (SWI/SNF) is an ATP-dependent chromatin remodeler complex that repositions nucleosomes, and is thought to predominately facilitate transcriptional *activation*^10,60–72^. Given their respective canonical roles in transcriptional repression and activation, we address below this paradox of why PRC2.2 and BAF phenocopy in the context of ectoderm commitment.

hPSCs exposed to ectoderm-inducing media for 24 hours appropriately downregulated *NANOG* despite CRISPRi knockdown of *SMARCC1*, *SMARCE1* or *JARID2* (**Fig. 2d-e, Extended Data Fig. 2c-e**). While control ectoderm cells failed to reactivate *NANOG* when challenged with pluripotency media, *SMARCC1*-, *SMARCE1*-, and *JARID2*-deficient ectoderm cells inappropriately reactivated NANOG when challenged with pluripotency media (**Fig. 2d-e, Extended Data Fig. 2e**).

To complement these CRISPRi genetic knockdowns, we inhibited PRC2 and BAF with reversible, fast-acting chemical inhibitors to precisely assign when these chromatin complexes function. We pharmacologically inhibited PRC2 (using A-395^101^, EED226^102^, or UNC1999^103^) or BAF (using BRM014^104^ or ACBI1^105^) during 24 hours of ectoderm differentiation, and then subsequently withheld these inhibitors and exposed ectoderm cells to pluripotency media. These pharmacologic inhibitors phenocopied genetic disruption: *NANOG* was initially downregulated, but later reactivated upon pluripotency media challenge (**Fig. 2f, Extended Data Fig. 2f-g**). Taken together, PRC2.2 and BAF are dispensable for initial transcriptional downregulation of *NANOG* during ectoderm specification. However, PRC2.2 and BAF are required for largely irreversible ectoderm commitment, such that upon their disruption, ectoderm cells are trapped in a state of reversible specification, which can be undone by extracellular pluripotency signals.

CUT&RUN profiling^106^ of histone modifications suggested that PRC2.2 and BAF are both required for stable silencing of multiple pluripotency genes, including *NANOG* (**Extended Data Fig. 2h**). Upon 24 hours of ectoderm differentiation, *NANOG* was no longer transcribed, and the *NANOG* promoter and enhancer elements^107^ gained the repression-associated H3K27me3 mark (**Fig. 2g**). This pattern persisted even after pluripotency media re-exposure, reflecting stable lineage commitment even in the face of extracellular signals (**Fig. 2g**). In contrast, *JARID2*- or *SMARCC1*-deficient ectoderm cells challenged with pluripotency media re-initiated *NANOG* transcription (**Fig. 2g**), which molecularly reflects failed ectoderm commitment.

## PRC2.2, but not PRC2.1, enforces ectoderm commitment

Intriguingly, our genome-wide CRISPRi screen revealed that the PRC2.2 subunit *JARID2*, but not PRC2.1 subunits, was essential for ectoderm commitment (**Extended Data Fig. 3a**). We thus explored this apparent divergence. While both PRC2.1 and PRC2.2 harbor the core H3K27 methyltransferase machinery, PRC2.1 additionally contains PCL1/PHF1, PCL2/MTF2, PCL3/PHF19, LCOR/PALI1, or LCORL/PALI2, whereas PRC2.2 harbors accessory subunits JARID2 and AEBP2^98–100^ (**Fig. 3a**). In certain contexts, PRC2.1 and PRC2.2 are largely redundant and bind almost identical genes^108,109^.

**Figure 3.**
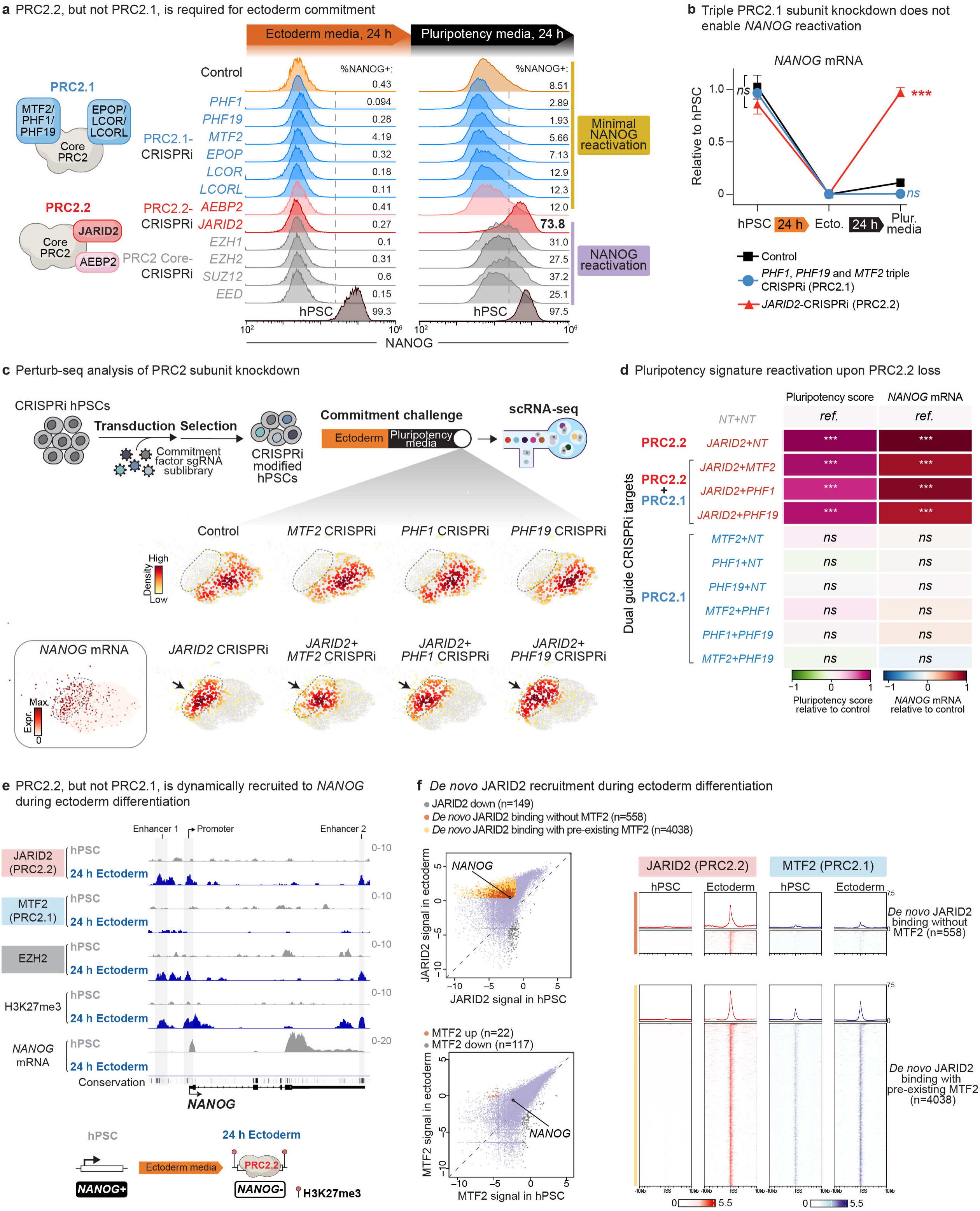
PRC2.2, but not PRC2.1, enforces human ectoderm commitment. (a) Intracellular flow cytometry of H1 CRISPRi hPSCs depleted of individual PRC2.1, PRC2.2 or core PRC2 subunits by CRISPRi, which were exposed to ectoderm-inducing media for 24 h and then challenged with pluripotency media for 24 h. N = 2 biological replicates. (b) Quantitative PCR of H1 *PHF1/PHF19/MTF2*-CRISPRi, *JARID2*-CRISPRi, or control-CRISPRi hPSCs exposed to ectoderm-inducing media for 24 h and then challenged with pluripotency media for 24 h. Data depict mean ± standard deviation (SD). N = 2 biological replicates. (c) Perturb-seq of hPSCs carrying the indicated CRISPRi perturbations after 24 h ectoderm induction followed by challenge with pluripotency media for 24 h. Cells are projected in a shared UMAP embedding space. Left: *NANOG* expression across all cells, with color indicating expression level. Right: gray dots indicate cells from all conditions; colored dots represent cells from the indicated perturbation, with color indicating cell density. N = 1 biological replicate. (d) Perturb-seq analysis of hPSCs carrying the indicated CRISPRi perturbations after 24 h ectoderm induction and subsequent 24 h re-exposure to pluripotency media. The heatmap depicts a transcriptional module score^146^ reflecting pluripotency gene expression (pluripotency score) and *NANOG* mRNA levels, both relative to the non-targeting control (NT+NT). Colors indicate relative changes. N = 1 biological replicate. (e) JARID2, MTF2, EZH2, and H3K27me3 CUT&RUN and bulk RNA-seq of H1 hPSCs exposed to ectoderm-inducing media for 24 h. N = 2 biological replicates. (f) CUT&RUN measurement of genome-wide changes in JARID2 and MTF2 occupancy upon ectoderm induction for 24 h. Left: Scatter plots showing differential JARID2 or MTF2 occupancy in H1 undifferentiated hPSCs vs. 24 h ectoderm. Each dot represents one genomic locus. Right: JARID2 and MTF2 occupancy in H1 undifferentiated hPSCs vs. 24 h ectoderm across the indicated groups of genomic loci. Histograms depict mean signal across genomic loci. Heatmaps depict raw signal, with each row representing one genomic locus. N = 2 biological replicates. *n.s., not significant (p ≥ 0.05); *p < 0.05, **p < 0.01, and ***p < 0.001*

While the PRC2.2 subunit *JARID2* was essential to prevent NANOG reactivation in ectoderm in response to pluripotency media treatment, individually knocking down PRC2.1 subunits (*PHF1/PCL1*, *MTF2/PCL2*, *PHF19/PCL3*, *EPOP*, *LCOR/PALI1*, or *LCORL*/*PALI2*) did not foster NANOG reactivation (**Fig. 3a**, **Extended Data Fig. 3b-c**). Ectoderm cells also failed to reactivate *NANOG* in response to pluripotency media treatment despite combinatorial CRISPRi knockdown^110^ of PRC2.1 subunits *PHF1*, *MTF2*, and *PHF19*, which fully disrupts the PRC2.1 complex^109^ (**Fig. 3b, Extended Data Fig. 3d-e**). The diverging requirement for PRC2.1 vs. PRC2.2 in ectoderm commitment supports emerging ideas that these complexes can harbor differing functions in certain contexts^111–114^.

While JARID2 was critical for ectoderm commitment, interestingly the other PRC2.2 subunit, AEBP2, was dispensable (**Fig. 3a**, **Extended Data Fig. 3a-c**). Our functional results are consistent with how JARID2 and AEBP2 execute different functions within PRC2.2: remarkably, AEBP2 can inhibit PRC2 enzymatic activity^115^. Indeed, *Aebp2*^-/-^ mice exhibit a Trithorax phenotype^116^, which is the opposite of expectations for a Polycomb group protein. This divergence between JARID2 and AEBP2 in ectoderm commitment illustrates how genome-wide CRISPRi screens can assign different phenotypes to proteins in the same complex.

To more systematically analyze the effects of PRC2.1 or PRC2.2 depletion, we implemented Perturb-seq^117^, which monitors the effects of genetic perturbations through scRNAseq. To this end, we introduced various combinations of CRISPRi sgRNAs, subjected hPSCs to ectoderm differentiation followed by pluripotency media challenge, and performed scRNAseq (**Fig. 3c**, **Extended Data Fig. 3f-k**). As expected, control and PRC2.1-deficient ectoderm cells largely failed to reactivate *NANOG* expression upon pluripotency media challenge (**Fig. 3c**). By contrast, *JARID2*-deficient ectoderm cells adopted a distinct transcriptional state marked by *NANOG* reactivation (**Fig. 3c**). Combinatorial elimination of *JARID2* alongside PRC2.1 subunits did not exacerbate the phenotype (**Fig. 3c**), underscoring the importance of *JARID2*. Beyond monitoring *NANOG* expression, we quantified the activity of a pluripotency transcriptional signature (**Extended Data Fig. 3l**). Upon challenge with pluripotency medium, *JARID2*-deficient ectoderm cells reactivated the pluripotency transcriptional signature to a significantly greater extent than controls (**Fig. 3d**). By contrast, ectoderm cells depleted of PRC2.1 subunits exhibited pluripotency scores similar to controls when challenged with pluripotency media (**Fig. 3d**). Taken together, although both PRC2.1 and PRC2.2 harbor the core H3K27 methyltransferase machinery, PRC2.2 is selectively required for ectoderm commitment and largely irreversible *NANOG* silencing.

CUT&RUN mapping of genome-wide PRC2.1 vs. PRC2.2 binding provided insights into the mechanistic basis of this dichotomy. In undifferentiated hPSCs, *NANOG* was transcribed, and was minimally bound by PRC2.1 subunit MTF2 or the PRC2.2 subunit JARID2 (**Fig. 3e**). However, upon 24 hours of ectoderm differentiation, JARID2 occupied the *NANOG* promoter and two flanking enhancer regions^107^, whereas MTF2 showed no detectable binding to these regions (**Fig. 3e**). While JARID2 and MTF2 bind similar regions in hPSCs^108,109^ (**Extended Data Fig. 3m-n**), their genomic occupancies diverged during differentiation. JARID2 bound 558 genomic regions *de novo* without MTF2 during ectoderm differentiation (**Fig. 3f**, **Supplementary Data Table 2**). By contrast, MTF2 was more static, and displayed significantly increased binding at only 22 loci in ectoderm cells (**Fig. 3f**, **Supplementary Data Table 2**). *De novo* JARID2 binding was observed at a suite of genes that were downregulated upon ectoderm differentiation, including pluripotency and signaling genes (**Extended Data Fig. 3o**). In summary, while PRC2.1 and PRC2.2 subunits are both expressed (**Extended Data Fig. 3p**), they diverge in their functions: PRC2.2 is dynamically recruited to *NANOG* upon ectoderm differentiation and is required for stable *NANOG* silencing, whereas PRC2.1 is not.

## PRC2.2 is recruited during, and functionally stabilizes, ectoderm commitment

To define ectoderm commitment mechanisms, we analyzed the consequences of *JARID2* disruption. *JARID2*-CRISPRi hPSCs differentiated normally into *NANOG*- *FOXD3*- *OTX2*+ *SOX21*+ ectoderm within 24 hours (**Fig. 4a**, **Extended Data Fig. 4a**). However, when challenged with pluripotency media, *JARID2*-CRISPRi ectoderm cells inappropriately reverted to hPSC-like states, as shown by bulk RNA-seq, single-cell RNA-seq, and morphology (**Fig. 4a-b**, **Extended Data Fig. 4b**). Reverted *JARID2*-CRISPRi ectoderm cells functionally reacquired pluripotency, as they were capable of subsequent endoderm, mesoderm, and ectoderm differentiation (**Fig. 4c**, **Extended Data Fig. 4c**).

**Figure 4.**
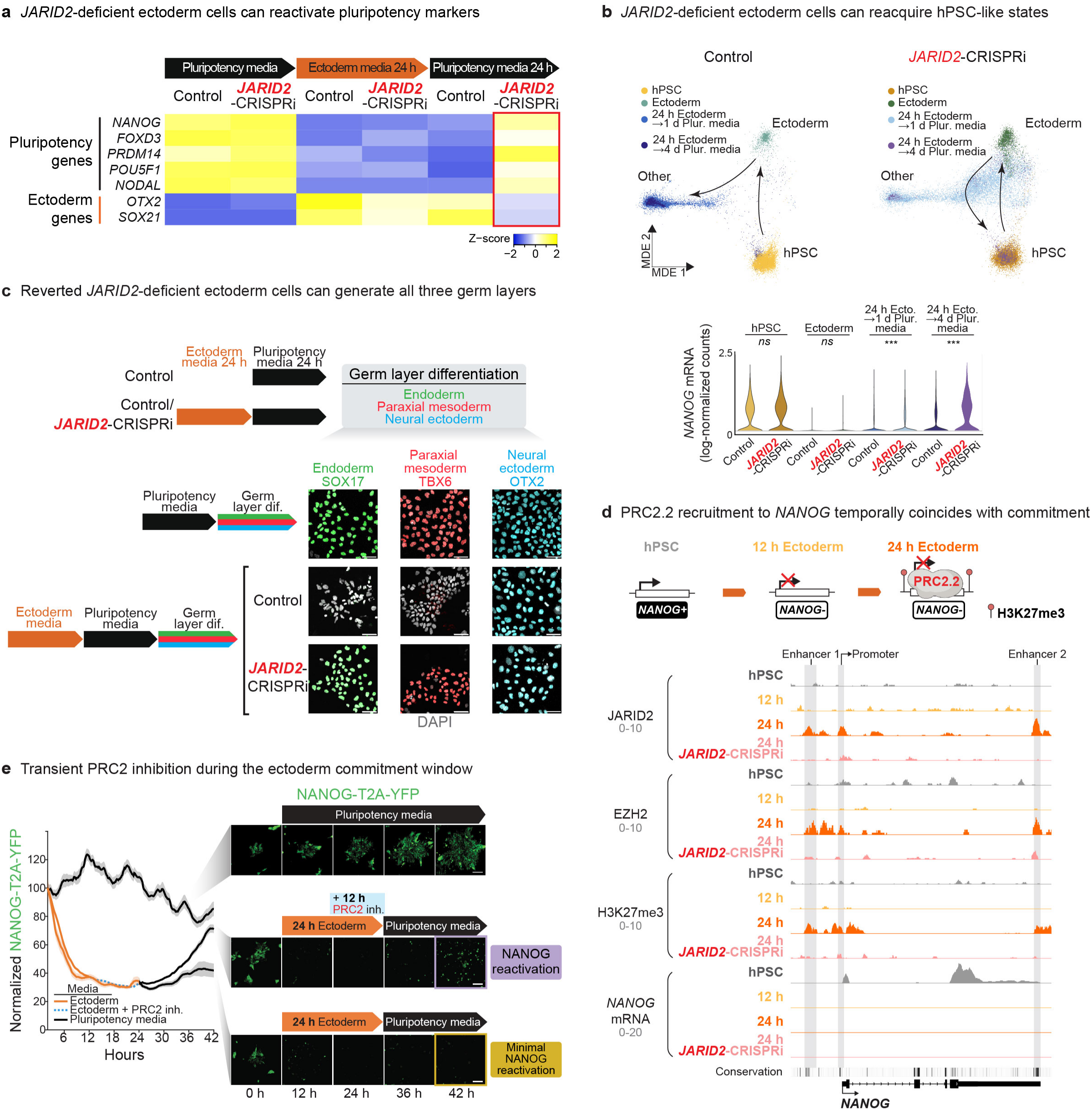
PRC2.2 is recruited to the *NANOG* locus during, and functionally executes, ectoderm commitment. (a) Bulk RNA-seq of H1 *JARID2*-CRISPRi or control-CRISPRi cells exposed to ectoderm-inducing media for 24 h and then challenged with pluripotency media for 24 h. Heatmap shows averaged gene expression levels of selected markers, displayed as per-gene z-scores. N = 2 biological replicates. (b) Single-cell RNA-seq of H1 *JARID2*-CRISPRi or control-CRISPRi cells exposed to ectoderm-inducing media for 24 h and then challenged with pluripotency media for 1 or 4 d. Top: MDE visualization. Bottom: Violin plots of single-cell *NANOG* mRNA levels. N = 1 biological replicate. (c) Immunofluorescence images of H1 *JARID2*-CRISPRi or control-CRISPRi hPSCs exposed to ectoderm-inducing media for 24 h, challenged with pluripotency media for 24 h, and finally treated with definitive endoderm-, paraxial mesoderm-, or anterior neural ectoderm-inducing media for 48 hrs. As positive controls, H1 control-CRISPRi hPSCs were directly treated with endoderm-, paraxial mesoderm-, or anterior neural ectoderm-inducing media for 48 hrs. Scale bar: 10 μm. N = 2 biological replicates. (d) JARID2, EZH2, and H3K27me3 CUT&RUN and bulk RNA-seq of H1 *JARID2*-CRISPRi and control-CRISPRi hPSCs prior to differentiation, or after exposure to ectoderm-inducing media for 12 h or 24 h. N = 2 biological replicates. (e) Live imaging of H9 *NANOG-T2A-YFP; CMV-H2B-miRFP670nano3* hPSCs. Normalized single-cell trajectories (left) and representative images (right) are shown for hPSCs (N = 70), hPSCs exposed to ectoderm-inducing media for 24 h and then challenged with pluripotency media (N = 37), and hPSCs exposed to ectoderm-inducing media for 12 h followed by ectoderm-inducing media with UNC1999 (PRC2 inhibitor) prior to challenge with pluripotency media (N = 254). Images were acquired every 10 min. Shading indicates SEM. Scale bar: 500 μm. *n.s., not significant (p ≥ 0.05); *p < 0.05, **p < 0.01, and ***p < 0.001*

PRC2.2 engagement of the *NANOG* locus temporally coincided with the ectoderm commitment window that locks in *NANOG* silencing. In 12-hour ectoderm cells that have undergone lineage specification, *NANOG* was not transcribed; however, the *NANOG* locus was not yet decorated by JARID2, EZH2, or H3K27me3 (**Fig. 4d**). This reflects how PRC2.2 is dispensable for the reversible transcriptional silencing of *NANOG* in 12-hour ectoderm cells. However, in 24-hour ectoderm cells that have achieved lineage commitment, JARID2, EZH2, and H3K27me3 were recruited to the *NANOG* promoter and enhancer elements^107^ (**Fig. 4d**). Similar kinetics of PRC2.2 recruitment were observed at other pluripotency loci (**Extended Data Fig. 4d**). *JARID2* CRISPRi knockdown largely reduced the accumulation of EZH2 and H3K27me3 at the *NANOG* locus in 24-hour ectoderm cells (**Fig. 4d**).

Given this brief temporal window of PRC2.2 recruitment from 12-24 hours of ectoderm differentiation, we hypothesized that pharmacologic PRC2 inhibition during this short 12-hour interval would compromise lineage commitment. Indeed, this was the case, as revealed by live imaging of *NANOG-T2A-YFP* hPSCs (**Fig. 4e, Extended Data Fig. 4e**). Taken together, PRC2.2 is dispensable for initial *NANOG* downregulation in the 0-12 hour specification window, but stabilizes long-term silencing in the 12-24 hour commitment period.

## PRC2 and BAF safeguard ectoderm commitment in mouse embryos

To ask if PRC2 and BAF are likewise critical for ectoderm commitment in embryos, we turned to *ex utero* mouse embryo cultures^118^, which permit reversible experimental perturbations that are otherwise difficult to achieve *in utero* using permanent genetic knockouts. We developed a two-phase procedure. In the first phase, E5.75 mouse embryos were isolated prior to gastrulation, and PRC2 or BAF enzymatic activity was transiently inhibited using small molecules^103,104^ for 24 hours *ex utero* (approximately modeling E5.75-E6.75), encompassing the initial emergence of definitive ectoderm at E6.75^37,78^. PRC2 or BAF inhibition did not impair the initial downregulation of NANOG in mouse ectoderm cells (**Fig. 5a**), consistent with the *in vitro* findings above.

**Figure 5.**
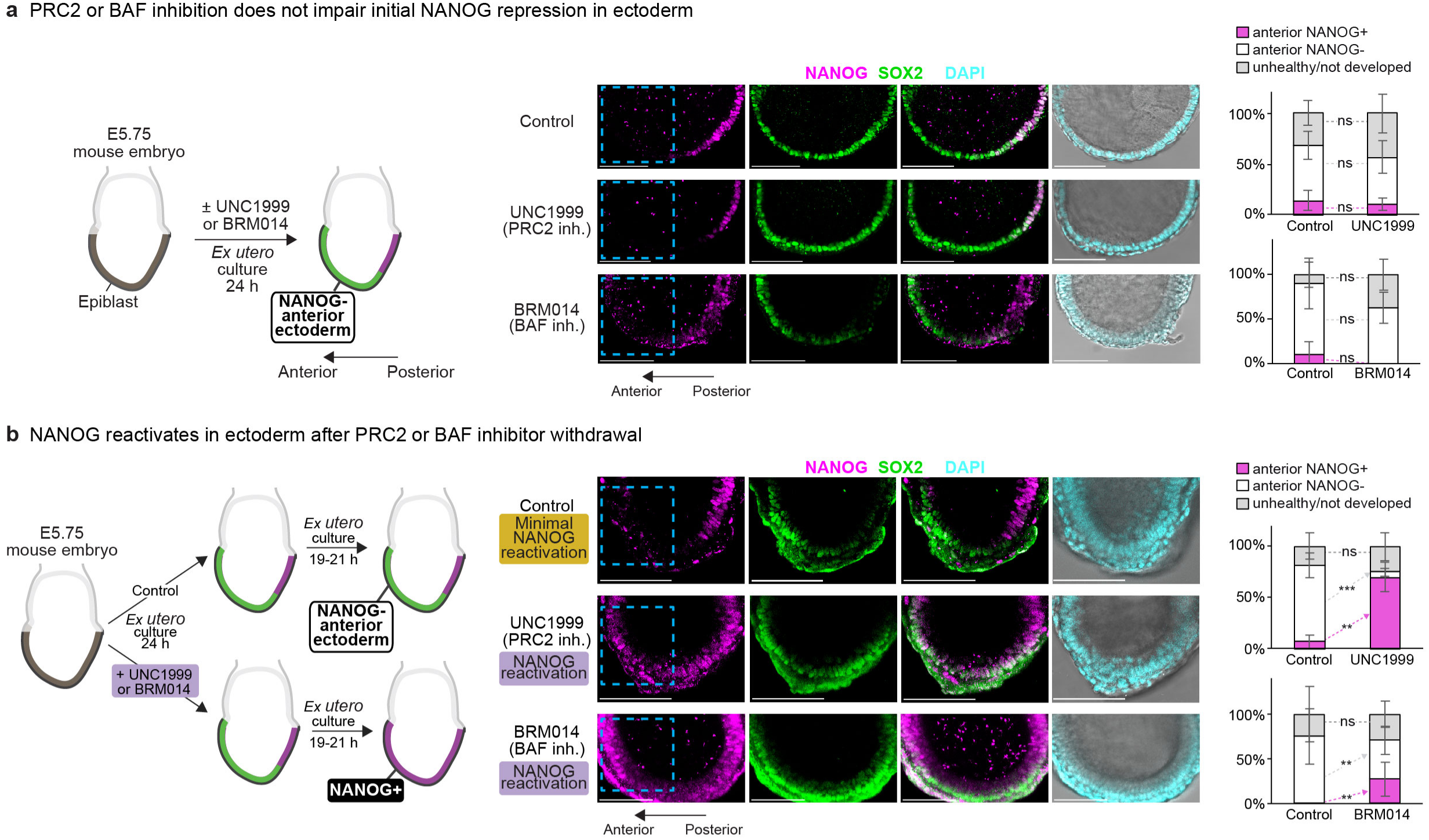
Transient PRC2 or BAF pharmacological inhibition in *ex utero* mouse embryos disrupts ectoderm commitment. (a) Immunofluorescence images of E5.75 mouse embryos cultured *ex utero* for 24 h with DMSO, UNC1999, or BRM014 (N = 28 and 20 for DMSO and UNC1999; N = 10 and 8 for DMSO and BRM014, respectively). Scale bar: 100 μm. (b) Immunofluorescence images of E5.75 mouse embryos cultured *ex utero* for 24 h with DMSO, UNC1999, or BRM014, followed by additional 19-21 h culture in inhibitor-free medium (N = 12 and 20 for DMSO and UNC1999; N = 5 and 28 for DMSO and BRM014, respectively). Scale bar: 100 μm. *n.s., not significant (p ≥ 0.05); *p < 0.05, **p < 0.01, and ***p < 0.001*

In the second phase, PRC2 or BAF inhibitors were subsequently withdrawn for 19-21 additional hours of *ex utero* culture, approximately modeling E6.75-E7.5. Remarkably, in 70.0% of embryos that had been previously treated with PRC2 inhibitor, NANOG was reactivated in SOX2+ ectoderm cells located in the anterior embryo (**Fig. 5b**). Additionally, 27.1% of embryos that had been previously exposed to the BAF inhibitor also exhibited NANOG reactivation in SOX2+ anterior ectoderm cells (**Fig. 5b**). By contrast, NANOG reactivation was only observed in 0-6.7% of control embryos (**Fig. 5b**). In summary, complementary *in vitro* hPSC and *ex utero* mouse embryo systems suggest that transient PRC2 or BAF inhibition during ectoderm differentiation corrupts commitment, such that ectoderm cells can subsequently reactivate NANOG.

## BAF physically associates with PRC2.2

It was surprising that the genome-wide CRISPRi screen revealed that BAF is necessary for the stable transcriptional repression of *NANOG*, as BAF is thought to primarily activate transcription^10,60–72^. Additionally, since BAF and PRC2.2 are both required for ectoderm commitment, this raised the question of how they relate to one another.

To gain mechanistic insights, we performed co-immunoprecipitation (co-IP) followed by mass spectrometry to identify the binding partners of BRG1, the BAF ATPase (**Fig. 6a**). As a positive control, BRG1 physically interacted with BAF subunits and other complexes (e.g., NuRD and spliceosome) identified in past BAF interactome studies^119^ (**Fig. 6a**). Remarkably, PRC2.2 (JARID2) and PRC2 core complex (EZH2, SUZ12, EED) subunits co-purified with BRG1, while PRC2.1 subunits were largely absent (**Fig. 6b**). The diverging tendencies of PRC2.1 and PRC2.2 to interact with BAF may contribute to their functional divergence. Co-IP followed by Western Blotting confirmed reciprocal interactions between JARID2 and BRG1 in hPSC-derived ectoderm cells (**Fig. 6c**). A second independent method, proximity ligation assay^120^, further confirmed close physical proximity between BRG1 and JARID2, with proximity-induced puncta in the nucleus of ectoderm cells (**Fig. 6d**, **Extended Data Fig. 5a**).

**Figure 6.**
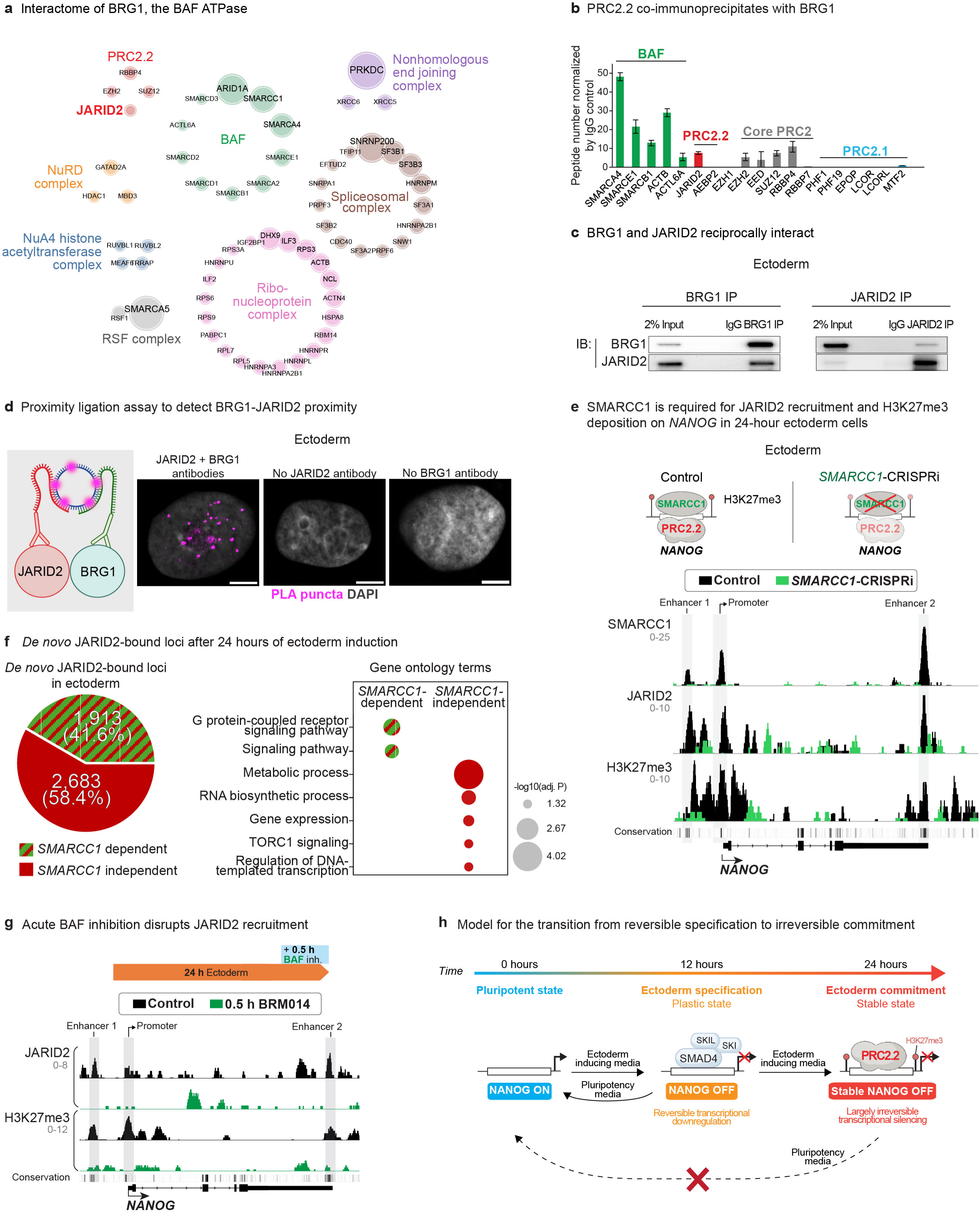
BAF physically associates with PRC2.2, and is required for PRC2.2 recruitment to the *NANOG* locus during the commitment window. **(a)** BRG1 co-immunoprecipitation followed by mass spectrometry in H1 hPSCs. Bubble plot shows BRG1 interactors, with bubble size representing normalized spectral counts. N = 2 biological replicates. (b) Co-immunoprecipitation followed by mass spectrometry to detect interactions between BRG1 and various PRC2 subunits in H1 hPSCs. Unique peptide spectral counts normalized to IgG control are shown. Data depict mean ± SD. N = 2 biological replicates. (c) Reciprocal co-immunoprecipitation followed by Western Blot analysis of H1 hPSCs exposed to ectoderm-inducing media for 24 h. BRG1 immunoprecipitate was probed for JARID2. JARID2 immunoprecipitate was probed for BRG1. As controls, input and control IgG immunoprecipitant are shown. (d) Proximity ligation assay to detect BRG1 and JARID2 proximity in H1 hPSCs exposed to ectoderm-inducing media for 24 h. As negative controls, either the BRG1 or JARID2 antibody was omitted. Scale bar: 5 μm. (e) SMARCC1, JARID2, and H3K27me3 CUT&RUN at the *NANOG* locus in H1 *SMARCC1*-CRISPRi and control-CRISPRi hPSCs exposed to ectoderm-inducing media for 24 h. N = 2 biological replicates. (f) Pie chart depicting the numbers of genomic loci bound *de novo* by JARID2 upon H1 hPSC exposure to ectoderm-inducing media for 24 h. Loci are categorized by whether JARID2 occupancy was decreased by *SMARCC1* CRISPRi knockdown. Numbers indicate loci in each category. (g) JARID2 and H3K27me3 CUT&RUN at the *NANOG* locus in H1 hPSCs exposed to ectoderm-inducing media for 24 h, with or without BRM014 treatment during the final 30 min of ectoderm differentiation (23.5–24 h). (h) Model of how reversible specification segues into irreversible commitment. This entails a two-step process to silence pluripotency genes. First, SMAD4 transcriptionally downregulates *NANOG* during ectoderm specification (Smolyar et al., submitted). However, *NANOG* is reversibly silenced in specified ectoderm. BAF and PRC2.2 subsequently impose a state of largely irreversible gene silencing during commitment.

## BAF is acutely necessary for PRC2.2 recruitment during the commitment window

BAF was functionally required for JARID2 recruitment to the *NANOG* locus. In control 24-hour ectoderm cells, the *NANOG* promoter and enhancer elements^107^ were occupied by JARID2, H3K27me3, and SMARCC1 (**Fig. 6e**), consistent with a state of largely irreversible transcriptional silencing, as revealed by our above functional studies. Strikingly, CRISPRi knockdown of *SMARCC1* led to a failure to recruit JARID2 and H3K27me3 to the *NANOG* locus (**Fig. 6e**). Likewise, JARID2 and H3K27me3 deposition at other pluripotency genes depended upon SMARCC1 (**Extended Data Fig. 5b**). Of the 4596 genomic regions that gained JARID2 upon ectoderm differentiation, SMARCC1 was required for *de novo* JARID2 recruitment to 41.6% of these regions (**Fig. 6f**, **Supplementary Data Table 3**). SMARCC1 was particularly important for JARID2 recruitment to genes linked to cell signaling (**Fig. 6f**). BAF thus appears to facilitate PRC2.2 access to many of its targets during ectoderm lineage commitment.

Finally, we tested whether BAF is *acutely* necessary for JARID2 recruitment. We exploited a fast-acting inhibitor of BAF ATPase^104^ to assess its direct effects^66,67^. This overcomes a limitation of long-term genetic BAF knockdown, which triggers cascading indirect effects. Remarkably, JARID2 recruitment to the *NANOG* promoter and enhancer elements was largely blocked when BAF was inhibited for 30 minutes during the ectoderm commitment window (**Fig. 6g**). H3K27me3 levels at those *NANOG* regulatory elements likewise decreased (**Fig. 6g**). This is congruent with how BAF can promote PRC2 recruitment in other contexts, although PRC2.1 and PRC2.2 were not distinguished in these past studies^121–123^.

Taken together, BAF is acutely necessary for PRC2.2 recruitment and H3K27me3 deposition at critical pluripotency genes during ectoderm lineage commitment (**Fig. 6g**). Additionally, BAF preferentially interacts with PRC2.2, but not PRC2.1. This supplies a potential mechanistic basis for the divergent functions of PRC2.2 and PRC2.1 in ectoderm commitment.

## DISCUSSION

Lineage commitment entails a transition from reversible plasticity to irreversible stability, and thus safeguards cellular identity^2–5^. Inspired by classical embryological studies^24–30^, we challenged differentiating cells with alternative extracellular signals and executed genome-wide CRISPRi screens to discover perturbations that caused committed cells to renounce their identity in response to alternative conditions. We implemented this strategy in an *in vitro* model of human ectoderm differentiation wherein we discovered reversible lineage specification occurs in the first 12 hours, but largely irreversible lineage commitment ensues in the next 12 hours. BAF and PRC2.2 are dispensable for initial *NANOG* downregulation during ectoderm specification. Subsequently, BAF and PRC2.2 lock in *NANOG* silencing during commitment, stabilizing it from a reversibly to a largely irreversibly silenced state so that it becomes insensitive to extracellular signals. PRC2.2, but not PRC2.1, physically interacts with BAF and is required for stable *NANOG* silencing.

This challenges the prevailing model of Polycomb–BAF antagonism and highlights important functional differences between PRC2.1 and PRC2.2. More broadly speaking, our study reveals commitment mechanisms that stabilize cellular identity, after specification is completed. Genome-wide CRISPRi screening may represent a general strategy to discover regulators that flip the critical switch from reversibility to irreversibility during lineage commitment.

### Distinguishing lineage specification versus lineage commitment

We discover a two-step mechanism to silence pluripotency genes. First, initial transcriptional downregulation of *NANOG* is driven by SMAD4 and transcriptional co-repressors SKI and SKIL during the first 12 hours (Smolyar et al., submitted). However, these early factors establish a state of reversible silencing at the *NANOG* gene, which can be undone by challenging cells with pluripotency media. Second, PRC2.2 and BAF stabilize *NANOG* transcriptional silencing from a reversible to a largely irreversible state.

Our study impinges upon the classical question of what mechanisms initiate or sustain gene silencing^124,125^. Influential early studies in PSCs showed that *chronic* loss of PRC2 compromises gene silencing during differentiation^126,127^. However, by studying finer developmental timescales, we reveal PRC2.2 is *acutely* dispensable for rapid pluripotency gene downregulation during 12 hours of ectoderm specification. During ectoderm differentiation, PRC2.2 does not initially establish transcriptional repression *de novo*. Rather, PRC2.2 acts on transcriptionally silent genes to impose a long-term “memory” of repression, consistent with one model of PRC2 function^128^. The kinetics of JARID2 recruitment to the *NANOG* locus, being largely absent at 12 hours but present at 24 hours of ectoderm differentiation, mechanistically tracks how specification functionally precedes commitment. Indeed, transcriptional downregulation often precedes PRC2 recruitment to promoters^128^. Separate mechanisms thus underlie gene silencing during specification vs. commitment, and can be elucidated through the high temporal resolution of *in vitro* differentiation.

### PRC2.2, but not PRC2.1, is essential for ectoderm lineage commitment

It is notable that PRC2.1 and PRC2.2 exert starkly different effects on ectoderm commitment, given that both harbor the core H3K27 methyltransferase machinery^98–100^. In undifferentiated PSCs where a steady-state transcriptional program is being perpetuated, PRC2.1 and PRC2.2 are functionally redundant, and share largely overlapping target genes^108,109^. Studying a dynamic developmental transition—the acute onset of ectoderm differentiation, wherein many genes are sharply turned off—revealed that PRC2.2, but not PRC2.1, drives ectoderm commitment. The functional differences between PRC2.1 and PRC2.2 were mechanistically reflected in their differing genomic targeting. The genome-wide binding of PRC2.1 subunit MTF2 largely remained static during ectoderm differentiation. However, PRC2.2 subunit JARID2 bound an expansive suite of new genomic loci in ectoderm cells, including *NANOG*. This expands our increasing appreciation of the functional differences between PRC2.1 and PRC2.2 in various contexts^111–114^.

Biochemically, why is JARID2 critical for ectoderm commitment? The core H3K27 methyltransferase machinery maintains pre-existing transcriptional repression: it is enzymatically activated by pre-existing H3K27me3, and deposits H3K27me3 on repressed genes^50–59^. However, incisive biochemical studies suggest a unique role for JARID2 in *de novo* H3K27me3 deposition at genes that lack H3K27me3. Methylated JARID2 mimics pre-existing H3K27me3 on histones and stimulates the enzymatic activity of the core H3K27 methyltransferase complex^98,129–131^. Indeed, we show that JARID2 is critical for *de novo* H3K27me3 deposition at the *NANOG* locus upon ectoderm commitment. *JARID2*-deficient ectoderm cells fail to accumulate H3K27me3 at the *NANOG* locus, and are entrapped in a state of reversible specification.

### BAF physically interacts with PRC2.2 and facilitates its access to genes destined for silencing

BAF is important for transcriptional activation^10,60–72^, and it was thus initially surprising that it also stabilizes the transcriptional silencing of *NANOG* during ectoderm commitment. There are two Polycomb Repressive Complexes: PRC1 ubiquitinates H2AK119, whereas PRC2 methylates H3K27^50–59^. In *Drosophila*, BAF famously opposes PRC1, as exemplified by *polycomb*^7^. BAF likewise opposes the repressive effects of PRC1 in biochemical assays^8,9^ and mammalian cells^10,11^. While BAF-PRC1 antagonism is well established, do BAF and PRC2 oppose one another or might they even cooperate in early development?

We discovered that BAF physically associates with PRC2.2 to a much greater degree than PRC2.1, and is functionally required for *de novo* JARID2 recruitment to 41.6% of genomic loci that gain JARID2 during ectoderm differentiation. Upon *SMARCC1* loss, there is a severe impairment in JARID2 and H3K27me3 accumulation at the *NANOG* locus in ectoderm cells, and commitment fails. BAF therefore facilitates PRC2.2 access to certain genes, at least in the dynamic developmental context of ectoderm differentiation. Indeed, BAF can promote PRC2 recruitment in other contexts, although PRC2.1 and PRC2.2 were not distinguished in past studies^121–123^. This adds to an increasing awareness that BAF imposes transcriptional repression in multiple contexts^121–123,132–135^. Our results raise the possibility that the previously reported antagonism between BAF and PRC2^11,136^ may predominately apply to PRC2.1, as opposed to PRC2.2.

How can the paradoxical roles of BAF in transcriptional activation and repression be reconciled? Developmental time might offer an explanation. For instance, BAF initially imposes X chromosome inactivation, but is later dispensable to maintain this inactive state^133,137^. This is evocative of our discovery that BAF initially facilitates the PRC2.2 engagement of pluripotency genes during ectoderm commitment. At later developmental stages, BAF plays other roles, including transcriptional activation^10,60–72^. Consequently, depleting BAF leads to a complex phenotype beyond impaired PRC2.2 recruitment.

### A general strategy to discover lineage commitment factors

Our study exemplifies the application of a modern technology—genome-wide CRISPRi screening—to a classical issue in developmental biology, namely lineage commitment. Landmark studies challenged embryonic cell populations with alternative external conditions to assess lineage commitment^24–30^. Coupling the ability to generate billions of cells of a particular lineage from hPSCs with genome-wide CRISPRi screening, we systematically discovered causal factors driving human ectoderm commitment. Differentiation entails two parallel feats: activation of lineage-specific programs, alongside relinquishing the ability to return to prior states^2–5,138,139^. While many genetic screens have focused on the drivers that activate new lineage-specific programs, the commitment mechanisms that stabilize cellular identity are equally important and deserving of attention. Here we focus on commitment regulators that restrict dedifferentiation, but our approach is generalizable to systematically discover what regulators restrict transdifferentiation^140–142^.

Looking towards the future, emerging methods to generate a myriad of cell-types from hPSCs together with systematic genome-wide CRISPRi screens could reveal a compendium of lineage commitment factors that operate in lockstep to make each stage of differentiation irreversible. Such a compendium of natural lineage commitment factors could provide an informative reference to interpret diseases of unnatural cellular plasticity such as cancer, where cells renounce their past identities and adopt new aberrant ones^6^. Indeed, BAF complex subunits are mutated in ∼20% of human cancers^12^, raising the possibility that such mutations may erode commitment and reopen earlier developmental programs.

## ACKNOWLEDGEMENTS

We thank Geovanni Janer Carattini and Lacramioara Bintu for contributing to preliminary experiments and Joanna Wysocka, Sofia Hu, Will Talbot, and Marius Wernig for feedback. Valerie Park, Liying Ou, Aaron McCarty, Catherine Carswell-Crumpton, Laura Dunkin-Hubby, Linda Heneghan, the Stanford Institute for Stem Cell Biology & Regenerative Medicine, the Stanford Stem Cell FACS Core Facility, and Ross Tomaino at Harvard Medical School’s Taplin Mass Spectrometry Facility provided infrastructure support. This work was supported by the NIH Director’s Early Independence Award DP5OD024558 (K.M.L.), Stanford Ludwig Center for Cancer Stem Cell Research and Medicine (K.M.L.), Anonymous, Fickel, and Gilbert families (K.M.L.), Howard Hughes Medical Institute (J.S.W.), Ludwig Center at MIT (J.S.W.), and NIH Centers of Excellence in Genomic Science (RM1HG009490) (J.S.W.). Y.Q. was supported by the Stanford Maternal and Child Health Research Institute Postdoctoral Fellowship and the Stanford Medicine Dean’s Postdoctoral Fellowship. D.-Y.C. was supported by NIH K99HD111676. W.W. was supported by NIH K00MH135633. K.M.L. was supported by the Packard Foundation Fellowship, Pew Scholar Program, Human Frontier Science Program Young Investigatorship (RGY0069/2019), and The Anthony DiGenova Endowed Faculty Scholar Fund.

## AUTHOR CONTRIBUTIONS

Y.Q., K. Smolyar, J. Jiang, R.A.S., J. Joung, and E.S.K. differentiated hPSCs and performed genome-wide CRISPRi screens. D.-Y.C. and M.Z.-G. cultured mouse embryos. W.W., K. Schaukowitch, Y.S.K., and G.R.C. performed biochemical and structural analyses. Y.Q., Z.Z., and R.N. performed live imaging. Y.Q., K. Smolyar, and S.C. performed genomic analyses. Y.Q., K. Smolyar, J.S.W., and K.M.L. led the study.

## EXTENDED DATA FIGURE LEGENDS

**Extended Data Figure 1.**
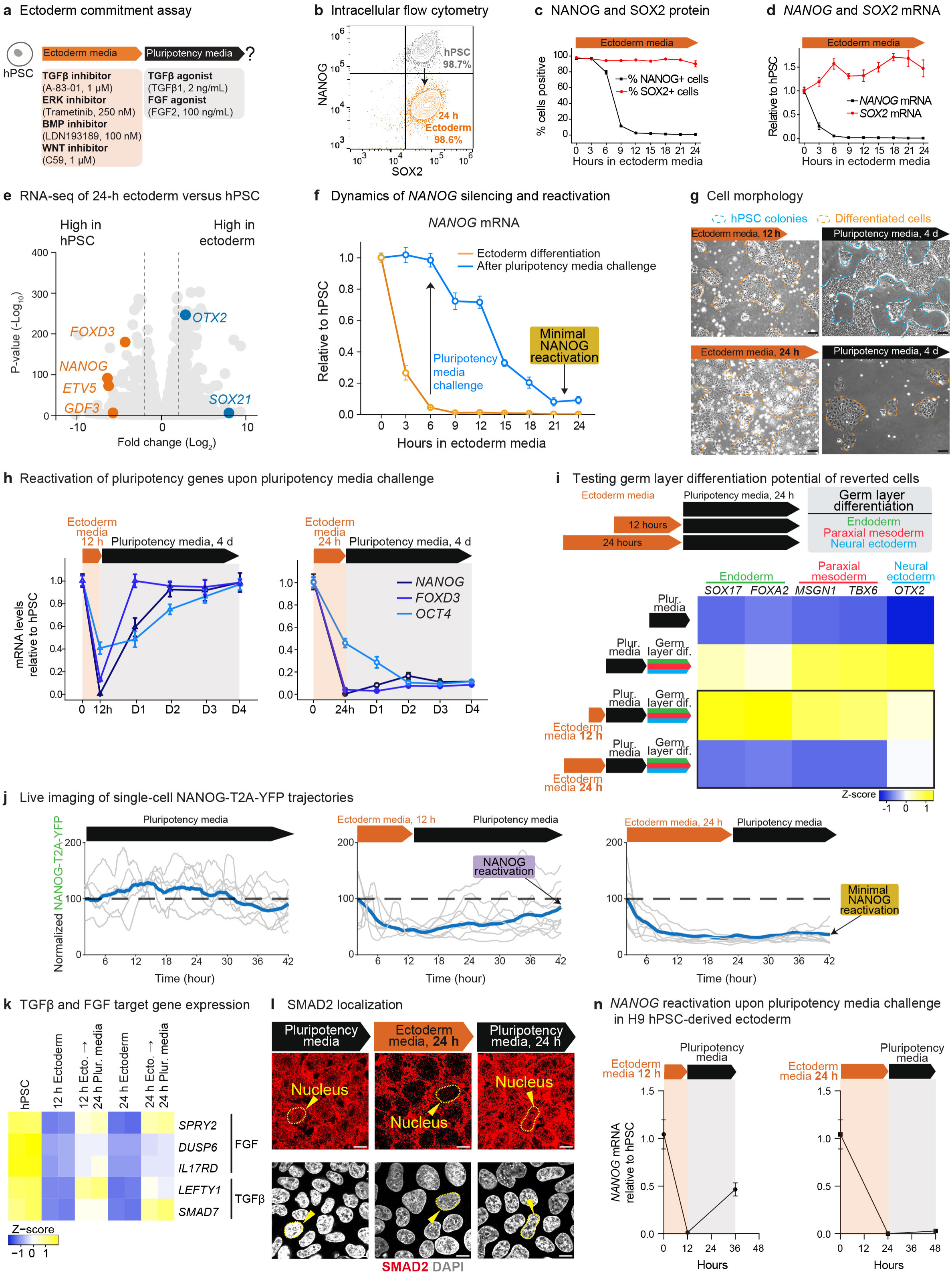
Experimental system to assess human ectoderm commitment, related to Figure 1. (a) Composition of definitive ectoderm-inducing media^37^ and pluripotency media^85^ employed in our experimental system to assess human ectoderm commitment. (b) Intracellular flow cytometry of H1 hPSCs (gray) exposed to ectoderm-inducing media for 24 h (orange). Percentages of cells in the indicated gates are shown. N = 2 biological replicates. (c) Intracellular flow cytometry of H1 hPSCs exposed to ectoderm-inducing media for varying durations. Data depict mean ± SD. N = 2 biological replicates. (d) Quantitative PCR of H1 hPSCs exposed to ectoderm-inducing media for varying durations. Data depict mean ± SD. N = 2 biological replicates. (e) Bulk RNA-seq volcano plot showing changes in gene expression upon exposure of H1 hPSCs to ectoderm-inducing media for 24 h. N = 2 biological replicates. (f) Quantitative PCR of H1 hPSCs exposed to ectoderm-inducing media for varying durations and then challenged with pluripotency media for 24 h. The orange curve shows *NANOG* expression during ectoderm differentiation. The blue curve shows *NANOG* expression after pluripotency media challenge. Data depict mean ± SD. N = 2 biological replicates. (g) Bright-field images of H1 hPSCs exposed to ectoderm-inducing media for 12 or 24h and then challenged with pluripotency media for 4 d. Scale bar: 100 μm. N = 2 biological replicates. (h) Quantitative PCR of H1 hPSCs exposed to ectoderm-inducing media for 12 or 24 h and then challenged with pluripotency media for 1-4 d. Data depict mean ± SD. N = 2 biological replicates. (i) Quantitative PCR of H1 hPSCs exposed to ectoderm-inducing media for 12 or 24 h, challenged with pluripotency media for 24 h, and finally treated with definitive endoderm-, paraxial mesoderm-, or anterior neural ectoderm-inducing media for 48 hrs. As positive controls, H1 hPSCs were directly treated with endoderm-, paraxial mesoderm-, or anterior neural ectoderm-inducing media. Heatmap shows mean gene expression levels of selected markers, displayed as per-gene z-scores. N = 2 biological replicates. (j) Live imaging of H9 *NANOG-T2A-YFP; CMV-H2B-miRFP670nano3* hPSCs. NANOG-T2A-YFP trajectories are shown, with thin lines representing 10 representative single cells and thick lines indicating the mean. hPSCs were exposed to ectoderm-inducing media for 12 or 24 h and then challenged with pluripotency media. Images were acquired every 10 min. (k) Bulk RNA-seq of H1 hPSCs exposed to ectoderm-inducing media for 12 or 24 h, and then challenged with pluripotency medium for 24 h. Heatmap shows mean gene expression levels of selected markers, displayed as per-gene z-scores. N = 2 biological replicates. (l) Immunofluorescence images of SMAD2 (red) and DAPI (gray) in H1 hPSCs maintained in pluripotency media, exposed to ectoderm-inducing media for 24 h, or exposed to ectoderm-inducing media for 24 h followed by 24 h in pluripotency media. Yellow dashed outlines indicate representative nuclei. Scale bar: 10 μm. N = 2 biological replicates. (m) Quantitative PCR of H9 hPSCs exposed to ectoderm-inducing media for 12 or 24 h and then challenged with pluripotency media for 24 h. Data depict mean ± SD. N = 2 biological replicates.

**Extended Data Figure 2.**
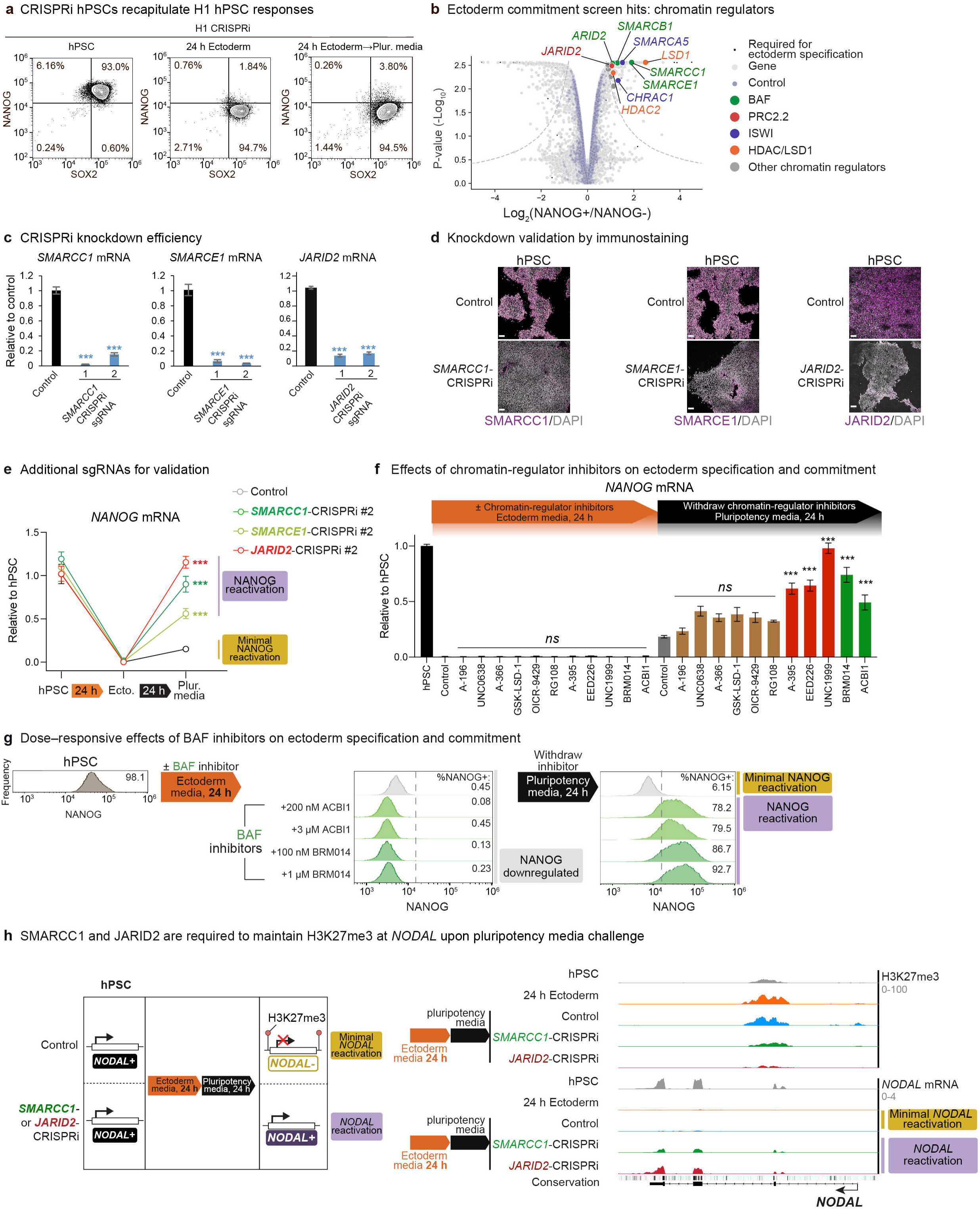
PRC2.2 and BAF are necessary for human ectoderm lineage commitment, related to Figure 2. (a) Intracellular flow cytometry of H1 CRISPRi hPSCs exposed to ectoderm-inducing media for 24 h, and then challenged with pluripotency media. N = 2 biological replicates. (b) Volcano plot of sgRNA enrichment in FACS-isolated NANOG+ versus NANOG- populations isolated from the genome-wide CRISPRi screen. Top hits are highlighted. (c) Quantitative PCR of H1 CRISPRi hPSCs transduced with *SMARCC1*, *SMARCE1*, or *JARID2* sgRNAs. Data depict mean ± SD. N = 2 biological replicates. (d) Immunofluorescence images of H1 CRISPRi hPSCs transduced with *SMARCC1*, *SMARCE1*, or *JARID2* sgRNAs. Scale bar: 100 μm. N = 2 biological replicates. (e) Quantitative PCR of H1 *JARID2*-CRISPRi, *SMARCC1*-CRISPRi, *SMARCE1*-CRISPRi, or control-CRISPRi hPSCs exposed to ectoderm-inducing media for 24 h and then challenged with pluripotency media for 24 h. This experiment entailed different CRISPRi sgRNAs than those used in Fig. 2e, thus serving as independent verification. Data depict mean ± standard deviation (SD). N = 2 biological replicates. (f) Quantitative PCR of H1 hPSCs exposed to ectoderm-inducing media for 24 h in the presence or absence of pharmacological inhibitors of various chromatin regulators, and then challenged with pluripotency media for 24 h in the absence of these inhibitors. Data depict mean ± SD. N = 2 biological replicates. (g) Intracellular flow cytometry of H1 hPSCs exposed to ectoderm-inducing media for 24 h in the presence or absence of pharmacological BAF inhibitors, and then challenged with pluripotency media for 24 h in the absence of these inhibitors. N = 2 biological replicates. (h) H3K27me3 CUT&RUN and bulk RNA-seq at the *NODAL* locus in H1 *JARID2*-, *SMARCC1*-, or control CRISPRi cells exposed to ectoderm-inducing media for 24 h and then challenged with pluripotency media for 24 h. N = 2 biological replicates. *n.s., not significant (p ≥ 0.05); *p < 0.05, **p < 0.01, and ***p < 0.001*

**Extended Data Figure 3.**
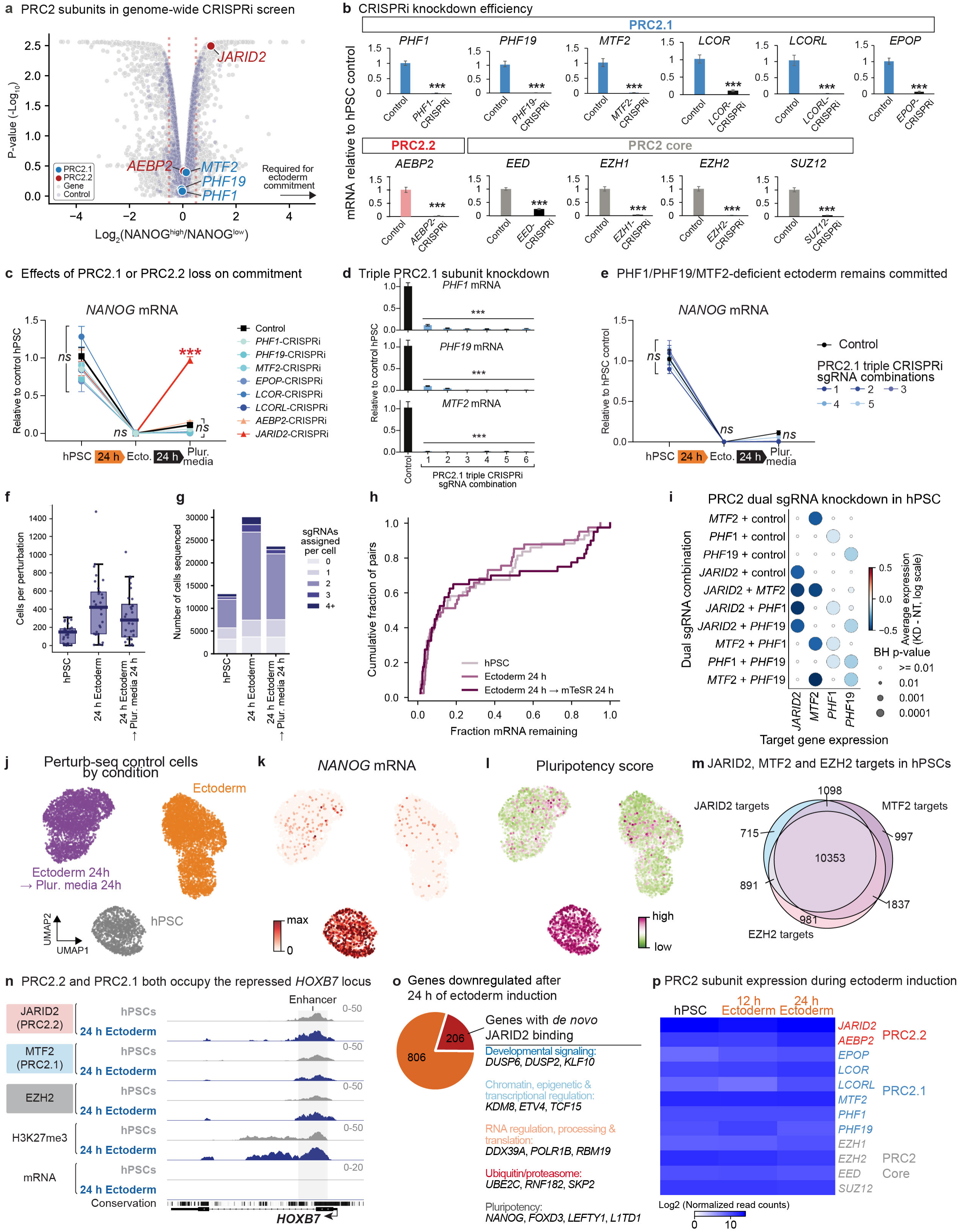
PRC2.2, but not PRC2.1, is required for ectoderm commitment, related to Figure 3. (a) Volcano plot depicting the results of the genome-wide CRISPRi ectoderm commitment screen, highlighting PRC2.1 and PRC2.2 subunits. (b) Quantitative PCR of H1 CRISPRi hPSCs transduced with the indicated sgRNAs. Data depict mean ± SD. N = 2 biological replicates. (c) Quantitative PCR of H1 CRISPRi hPSCs transduced with the indicated sgRNAs, exposed to ectoderm-inducing media for 24 h and then challenged with pluripotency media for 24 h. Data depict mean ± standard deviation (SD). N = 2 biological replicates. (d) Quantitative PCR of H1 CRISPRi hPSCs transduced with six different triple combinations of *PHF1*-, *PHF19-*, and *MTF2*-targeting sgRNAs. Data depict mean ± standard deviation (SD). N = 2 biological replicates. (e) Quantitative PCR of H1 CRISPRi hPSCs transduced with five different triple combinations of *PHF1*-, *PHF19-*, and *MTF2*-targeting sgRNAs, exposed to ectoderm-inducing media for 24 h and then challenged with pluripotency media for 24 h. Data depict mean ± standard deviation (SD). N = 2 biological replicates. (f) Perturb-seq quality control statistics depicting the number of H1 CRISPRi hPSCs at each stage of differentiation that received each perturbation. Each dot represents a single perturbation. N = 1 biological replicate. (g) Perturb-seq quality control statistics depicting the number of sgRNAs assigned to cells at each stage of differentiation of H1 CRISPRi hPSCs. N = 1 biological replicate. (h) Perturb-seq quantification of CRISPRi knockdown efficiencies at each stage of differentiation of H1 CRISPRi hPSCs. Cumulative distributions show the fraction of target gene mRNA remaining following CRISPRi knockdown across cell-types. Curves indicate the cumulative fraction of perturbation-target gene pairs with an mRNA fraction at or below the indicated value. N = 1 biological replicate. (i) Perturb-seq quantification of CRISPRi knockdown efficiencies in H1 CRISPRi hPSCs. The size of the circle indicates the degree of statistical significance with regard to gene knockdown. (j) Single-cell RNA-seq of H1 CRISPRi hPSCs in the Perturb-seq experiment that received control sgRNAs, which were exposed to ectoderm-inducing media for 24 h, and then challenged with pluripotency medium for 24 h. Cells were colored by differentiation stage. (k) Single-cell RNA-seq of H1 CRISPRi hPSCs in the Perturb-seq experiment that received control sgRNAs, which were exposed to ectoderm-inducing media for 24 h, and then challenged with pluripotency medium for 24 h. Cells were colored by *NANOG* expression. (l) Single-cell RNA-seq of H1 CRISPRi hPSCs in the Perturb-seq experiment that received control sgRNAs, which were exposed to ectoderm-inducing media for 24 h, and then challenged with pluripotency medium for 24 h. Cells were colored by their expression of a module score^146^ of pluripotency gene expression. (m) JARID2, MTF2, and EZH2 CUT&RUN of H1 hPSCs, with the Venn diagram depicting the degree to which their genomic targets overlap in the undifferentiated hPSC state. (n) JARID2, MTF2, EZH2, and H3K27me3 CUT&RUN and bulk RNA-seq of H1 hPSCs exposed to ectoderm-inducing media for 24 h. N = 2 biological replicates. (o) Overlap between genes downregulated upon 24 hours of ectoderm induction, as determined by bulk RNAseq (log2 foldchange < -1), and genes exhibiting *de novo* JARID2 binding. Representative overlapping genes are shown, grouped by functional category. (p) Heatmap showing the expression of PRC2 subunits in hPSCs and cells after 12 or 24 hours of ectoderm induction, as determined by bulk RNA-seq. Color intensity represents log2-transformed normalized read counts. *n.s., not significant (p ≥ 0.05); *p < 0.05, **p < 0.01, and ***p < 0.001*

**Extended Data Figure 4.**
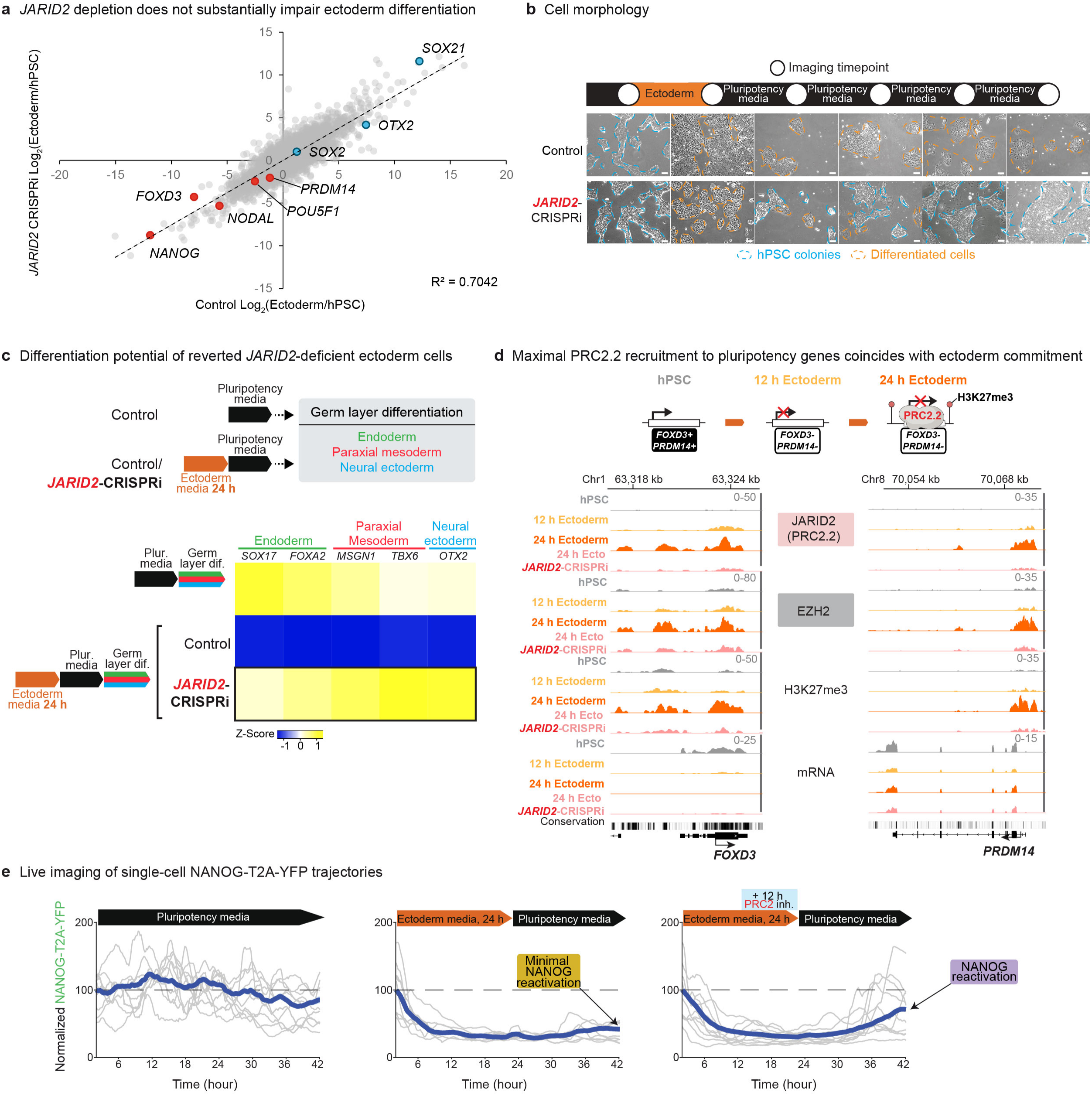
*JARID2* is required for human ectoderm commitment, related to Figure 4. (a) Bulk RNA-seq of H1 *JARID2*-CRISPRi and control-CRISPRi cells exposed to ectoderm-inducing media for 24 h. In the scatter plot, each point represents a gene, plotted by its log₂ fold change in 24 h ectoderm cells relative to undifferentiated hPSCs in the control-CRISPRi background (x axis) and log₂ fold change in 24 h ectoderm cells relative to undifferentiated hPSCs in the *JARID2*-CRISPRi background (y axis). Dashed line represents linear regression fit. (b) Bright-field microscopy images of H1 *JARID2*-CRISPRi and control-CRISPRi hPSCs exposed to ectoderm-inducing media for 24 h, followed by challenge with pluripotency media for 1-4 d. Scale bar, 100 μm. (c) Quantitative PCR of H1 *JARID2*- or control-CRISPRi hPSCs exposed to ectoderm-inducing media for 24 h, challenged with pluripotency media for 24 h, and finally treated with definitive endoderm-, paraxial mesoderm-, or anterior neural ectoderm-inducing media for 48 hrs. As positive controls, H1 control-CRISPRi hPSCs were directly treated with endoderm-, paraxial mesoderm-, or anterior neural ectoderm-inducing media for 48 hrs. Heatmap shows mean gene expression levels of selected markers, displayed as per-gene z-scores. N = 2 biological replicates. (d) JARID2, EZH2, and H3K27me3 CUT&RUN and bulk RNA-seq at the *FOXD3* and *PRDM14* loci in H1 *JARID2*-CRISPRi and control-CRISPRi hPSCs exposed to ectoderm-inducing media for 12 or 24 h. N = 2 biological replicates. (e) Live imaging of H9 *NANOG-T2A-YFP; CMV-H2B-miRFP670nano3* hPSCs. NANOG-T2A-YFP trajectories are shown, with thin lines representing 10 representative single cells and thick lines indicating the mean. Shown are undifferentiated hPSCs, hPSCs exposed to ectoderm-inducing media for 24 h and then challenged with pluripotency media, and hPSCs exposed to ectoderm-inducing media for 12 h followed by ectoderm-inducing media with UNC1999 (PRC2 inhibitor) prior to challenge with pluripotency media. Images were acquired every 10 min.

**Extended Data Figure 5.**
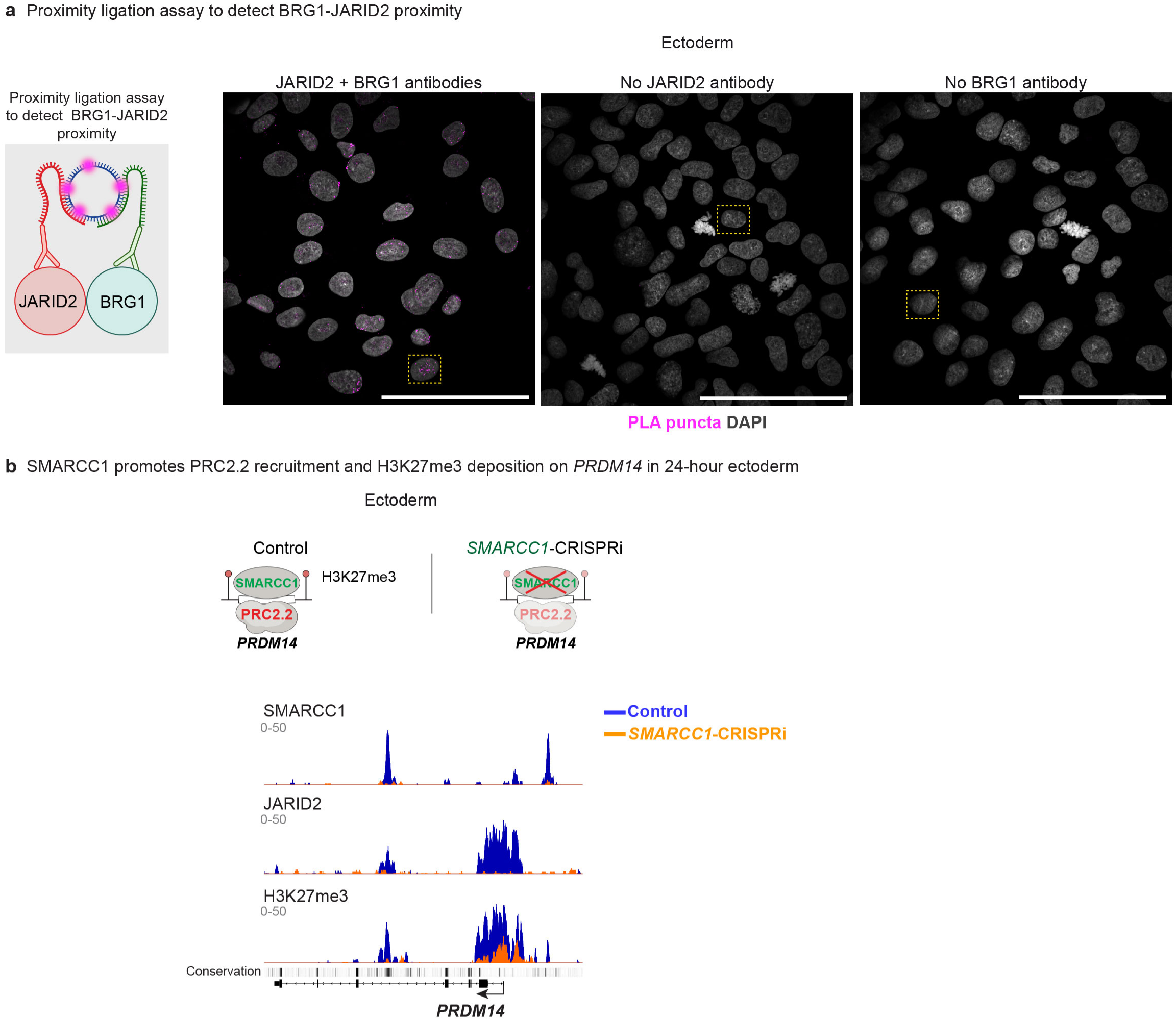
BAF physically associates with PRC2.2, and is required for PRC2.2 recruitment to the pluripotency gene locus during ectoderm commitment, related to Figure 6. (a) Proximity ligation assay to detect BRG1 and JARID2 proximity in H1 hPSCs exposed to ectoderm-inducing media for 24 h. As negative controls, either the BRG1 or JARID2 antibody was omitted. This is a wider field of view containing the same nuclei shown in Fig. 6d, which are indicated by boxes. Scale bar: 100 μm. (b) SMARCC1, JARID2, and H3K27me3 CUT&RUN at the *PRDM14* locus in H1 *SMARCC1*-CRISPRi and control-CRISPRi hPSCs exposed to ectoderm-inducing media for 24 h. N = 2 biological replicates.

## METHODS

### Cell culture

All cells in this study were cultured in standard incubator conditions (20% O2, 5% CO2 and 37 °C).

### Human pluripotent stem cell lines

Wild-type H1 and H9 hPSCs^147^ were obtained from WiCell. H1 *AAVS1-CAG-ZIM3 KRAB-dCas9-mCherry* hPSCs and H9 *NANOG-T2A-YFP; CMV-H2B-miRFP670nano3* hPSCs were generated in this study.

### Rodents

CD1 mice were acquired from Charles River (strain code 022) and used for mouse embryo culture experiments. Sprague-Dawley rats were acquired from Charles River (strain code 400) to obtain rat serum for mouse embryo culture experiments.

### Regulatory and ethical oversight

All hPSC experiments at Stanford University were approved by the Stem Cell Research Oversight committee. All animal procedures at the California Institute of Technology were approved by the Institutional Animal Care and Use Committee (protocol #1772), and performed in accordance with NIH guidelines.

### Human pluripotent stem cell line engineering

H1 *AAVS1-CAG-ZIM3 KRAB-dCas9-mCherry* hPSCs were engineered by knocking in a *CAG-ZIM3 KRAB-dCas9-mCherry* cassette encoding a CRISPRi effector (ZIM3 KRAB-dCas9)^96^ into the endogenous *AAVS1* safe harbor locus. Throughout this manuscript, these are referred to as “H1 CRISPRi-expressing hPSCs”.

H9 *NANOG-T2A-YFP; CMV-H2B-miRFP670nano3* hPSCs were generated by lentiviral transduction of *NANOG-T2A-iCaspase9-T2A-YFP* knock-in reporter hPSCs^90^ (referred to as “*NANOG-T2A-YFP*” hPSCs throughout this study) with the *pLVX-CMV-H2B-miRFP670nano3-IRES-BSD* construct. Transduced cells were selected with blasticidin to establish a stable population expressing nuclear H2B-miRFP670nano3, which was used for nuclear identification and single-cell tracking during live-cell imaging.

### Human pluripotent stem cell culture

Undifferentiated hPSCs were cultured in mTeSR Plus media supplemented with 1% penicillin/streptomycin on Geltrex-coated plates. Throughout this manuscript, we refer to mTeSR Plus media supplemented with 1% penicillin/streptomycin as “mTeSR”. When approximately 70-80% confluent, hPSCs were dissociated by incubation with Versene solution for 7 minutes at room temperature. After aspiration of the Versene solution, fresh mTeSR media was added, and colonies were gently detached by manual scraping to generate cell clumps. hPSC clumps were then reseeded onto freshly Geltrex-coated plates. A detailed protocol to maintain undifferentiated hPSCs is available^148^.

### Definitive ectoderm differentiation

hPSCs were dissociated into single cells using Accutase and plated at a density of ∼39,000-52,000 cells/cm^2^ (150,000-200,000 cells per well of a 12-well plate) on Geltrex-coated plates in mTeSR medium supplemented with 1 μM ROCK inhibitor thiazovivin. Prior to differentiation, hPSCs were briefly washed with DMEM/F12 to remove residual mTeSR. Definitive ectoderm differentiation was induced by culturing cells in A8301 (1 µM), Trametinib (250 nM), C59 (1 µM), and LDN193189 (100 nM) in Chemically Defined Medium 2 (CDM2) basal medium^37^.

CDM2 was prepared by combining 50% IMDM containing GlutaMAX, 50% F12 + GlutaMAX, polyvinyl alcohol (1 mg/mL), chemically defined lipid concentrate (1% v/v), 1-thioglycerol (450 µM), recombinant human insulin (0.7 µg/mL), human transferrin (15 µg/mL), and penicillin/streptomycin (1% v/v). Polyvinyl alcohol was suspended by gentle warming and magnetic stirring, followed by filtration through a 0.22 µm filter before use. A detailed protocol to prepare CDM2 basal medium is available^148^.

### Ectoderm commitment assay

hPSCs were subjected to definitive ectoderm differentiation (as described above) for various lengths of time. Ectoderm medium was then removed, cells were briefly washed with DMEM/F12, and then cells were transferred back to mTeSR for 1-4 days.

To test the functions of various chromatin regulators in ectoderm commitment, cells were subjected to ectoderm induction with the following small molecule inhibitors at various concentrations:

- A-196: 2 μM
- UNC1999: 1 μM
- A-395: 2 μM
- A-366: 2 μM
- EED226: 20 μM
- GSK-LSD-1: 50 nM
- OICR-9429: 1 μM
- RG108: 100 nM
- UNC0638: 1 μM
- BRM014: 0.1, 0.3, or 1 μM
- ACBI1: 0.2, 1, or 3 μM

### Germ layer differentiation

To test pluripotency, hPSCs and reverted ectoderm cells were differentiated into definitive endoderm, paraxial mesoderm, or anterior neural ectoderm for 48 hours each. hPSCs were dissociated into single cells using Accutase and plated at a density of ∼39,000-52,000 cells/cm^2^ (150,000-200,000 cells per well of a 12-well plate) on Geltrex-coated plates in mTeSR medium supplemented with 1 μM ROCK inhibitor thiazovivin. mTeSR was removed, cells were briefly washed with DMEM/F12, and then differentiation was initiated as described below.

- Definitive endoderm differentiation^40,149^ was induced by first culturing hPSCs in CDM2 supplemented with 100 ng/mL Activin, 3 µM CHIR99021 and 20 ng/mL FGF2 for 24 hours to generate anteriormost primitive streak. Cells were briefly washed with DMEM/F12, and then the medium was replaced with CDM2 supplemented with 100 ng/mL Activin and 250 nM LDN193189 for 24 hours to generate definitive endoderm.
- Paraxial mesoderm differentiation^89^ was induced by culturing cells in CDM2 supplemented with 100 ng/mL Activin, 3 µM CHIR99021 and 20 ng/mL FGF2 for 24 hours to generate anterior primitive streak. Cells were briefly washed with DMEM/F12, and then the medium was replaced with CDM2 supplemented with 1 µM A8301, 250 nM LDN193189, 3 µM CHIR99021 and 20 ng/mL FGF2 for 24 hours to generate paraxial mesoderm.
- Anterior neural ectoderm differentiation^37^ was induced by culturing cells in CDM2 supplemented with A8301 (1 µM), Trametinib (250 nM), C59 (1 µM), and LDN193189 (100 nM) for 24 hours to generate definitive ectoderm, as described above. The medium was then replaced with CDM2 supplemented with 1 µM C59, 1 µM A83-01 and 100 nM LDN193189 for 24 hours to generate anterior neural ectoderm.

### CRISPRi knockdown

H1 *AAVS1-CAG-ZIM3 KRAB-dCas9-mCherry* hPSCs were transduced with lentiviruses carrying gene-specific single-guide RNAs (sgRNAs). The lentivirus was produced in HEK293T cells by co-transfecting them with sgRNA expression and lentiviral packaging plasmids using Lipofectamine 3000 (Thermo Fisher Scientific) according to the manufacturer’s instructions. Viral supernatants were collected and used to transduce CRISPRi-expressing hPSCs, followed by puromycin selection for 5 to 7 days to select for cells carrying the sgRNA. The sgRNA sequences used in this study were selected from the genome-wide hCRISPRi-v2 library^97^ and are listed in **Supplementary Data Table 4**.

### Genome-wide CRISPRi screen

#### Transduction and selection

We performed genome-wide CRISPRi screens to evaluate the effect of perturbations in undifferentiated hPSCs, after 24 h of ectoderm differentiation, and upon commitment challenge with mTeSR pluripotency medium. Screens were performed from a single library transduction. H1 CRISPRi hPSCs were expanded on Cultrex UltiMatrix–coated plates in mTeSR Plus. hPSCs were dissociated to single cells and transduced in suspension by adding cells directly to virus-containing mTeSR Plus supplemented with 10 µM Y-27632, plated at 8 × 10^6^ cells per 15-cm plate across 45 plates. Screening was conducted using the genome-wide hCRISPRi-v2 top5 sgRNA library^97^. Media was changed 24 h after transduction to mTeSR Plus without Y-27632. Puromycin selection was initiated 48 h after transduction. Transduced cells were selected in mTeSR Plus supplemented with 3 µg/mL puromycin for 2 days, and subsequently recovered in mTeSR without puromycin for 24 h before plating for differentiation to ectoderm. Transduction efficiency was 39.2% BFP⁺ prior to selection and cells measured 85% BFP⁺ after selection, as determined by flow cytometry.

#### Differentiation, commitment challenge, and sample collection

Twenty-four hours before differentiation, selected cells were dissociated with Accutase and seeded at ∼4.2 × 10⁴ cells/cm^2^ (6.2 × 10^6^ cells per 15-cm plate) onto Geltrex-coated plates in mTeSR Plus supplemented with 10 µM Y-27632. Cells were briefly washed with 15 mL DMEM/F12 per plate, then 18 mL of ectoderm differentiation media was added per plate. After 24 hours, a subset of cells exposed to ectoderm differentiation media were washed with DMEM/F12 then challenged with mTeSR plus pluripotency media to assess commitment. Three screen samples were collected: (i) undifferentiated hPSCs maintained in mTeSR Plus, harvested on day 7 post-transduction; (ii) cells after 24 h of ectoderm differentiation, harvested on day 7 post-transduction alongside (i); and (iii) cells differentiated toward ectoderm for 24 h, then returned to mTeSR Plus for 24 h to challenge commitment, harvested on day 8 post-transduction. Eighteen 15-cm plates were harvested per screen sample and cryopreserved at -80°C in CryoStor CS10 prior to fixation, intracellular staining, and sorting. Harvests yielded 2.74 × 10⁸ cells for undifferentiated hPSCs, 3.32 × 10⁸ cells for 24 h ectoderm, and 9.04 × 10⁸ cells for the reversion-challenged population (1.51 × 10⁹ cells total), corresponding to approximately 2,600×, 3,200× and 8,600× representation of the 104,535-element hCRISPRi-v2 library prior to sorting.

#### Staining and sorting

The genome-wide screen samples assessing pluripotency, ectoderm specification, and ectoderm commitment were stained identically to appraise NANOG expression. Cryopreserved cells were thawed at 37 °C, then diluted 1:3 in azide- and protein-free PBS. Cells were washed twice in azide- and protein-free PBS (300 × g, 10 min, room temperature) and resuspended at 1 × 10^6^ cells/mL in staining solution (1 µL reconstituted LIVE/DEAD Fixable Near-IR Dead Cell Stain per 4 mL PBS) for 30 min at 4 °C, protected from light. Cells were washed (300 × g, 10 min, room temperature) into staining buffer (DPBS without Mg²⁺ or Ca²⁺, 1% FBS, 0.09% w/v sodium azide, pH 7.4–7.6), then fixed and permeabilized in BD Cytofix/Cytoperm solution at 10^6^ cells/mL for 20 min at 4°C. Cells were washed twice in 1× BD Perm/Wash buffer at 5 × 10^6^ cells/mL (800 × g, 5 min), resuspended in 1× BD Perm/Wash containing anti-NANOG-PE (1:10) and anti-SOX2-AF488 (1:500) at 100 µL per 10^6^ cells, and incubated for 30 min at room temperature in the dark. Cells were washed twice more (800 × g, 5 min) in 1× BD Perm/Wash and resuspended in staining buffer, then immediately sorted.

Compensation and gating controls were generated from unstained wild-type H1 hPSCs, heat-killed wild-type H1 hPSCs (65 °C, 5 min) for the viability-dye channel, and UltraComp eBeads single-stained with anti-SOX2-AF488 or anti-NANOG-PE. Sorting and collection tubes were pre-coated with PBS with 20% FBS for at least 2 h at room temperature to overnight at 4°C before collection.

Cells were sorted on a BD FACSAria IIu cell sorter at the Whitehead Institute Flow Cytometry Core. Viable singlets were identified by forward and side scatter, doublet discrimination, and exclusion of LIVE/DEAD Near-IR⁺ cells, then partitioned into NANOG-high and NANOG-low bins. Undifferentiated hPSCs were sorted into bins of 10% NANOG-low and 30% NANOG-high cells. In ectoderm differentiation and commitment screens, cell populations were sorted into bins of 30% NANOG-low and 10% NANOG-high cells.

#### Genomic DNA extraction and sgRNA amplification

Genomic DNA was recovered from fixed, sorted cells by direct lysis and crosslink reversal in 96-well plates. Sorted cells were resuspended in 100 µL lysis buffer (1% SDS, 10 mM EDTA, 50 mM Tris-HCl pH 8.1) per 1 million cells and incubated at 65 °C for 10 min. Samples were cooled to 37 °C, treated with 2 µL RNase cocktail (AM2286) for 30 min at 37 °C, then digested with 10 µL Proteinase K (P8107S) for 2 h at 37 °C followed by 20 min at 95 °C to reverse crosslinks. Genomic DNA was purified with 0.7× SPRI beads, washed three times in 70% ethanol, air-dried, and eluted in 55 µL 10 mM Tris-HCl pH 8.0. sgRNA sequences were amplified from 4 µg of genomic DNA per 100 µL reaction using NEBNext Ultra II Q5 Master Mix (50 µL) with a common forward primer (1 µL) and a sample-specific index primer (1 µL). All recovered genomic DNA per screen was input for PCR and amplified for sequencing. Cycling conditions were 98 °C for 30 s; 24 cycles of 98 °C for 10 s and 65 °C for 75 s; 65 °C for 5 min; hold at 4 °C. Reactions from the same sample were pooled, and 200 µL of the pooled product was purified by double-sided SPRI selection: beads were added at 0.65× and the supernatant retained, then beads were added to the supernatant at 1× and the captured amplicon eluted in 40 µL elution buffer.

### Quantitative PCR

Quantitative PCR was performed as previously described^150,151^. In brief, total RNA was extracted using the RNeasy Plus Kit according to the manufacturer’s instructions. RNA was reverse transcribed into cDNA using the High-Capacity cDNA Reverse Transcription Kit. qPCR was performed on a QuantStudio 5 qPCR machine using the SensiFAST SYBR Lo-ROX Kit. Primer sequences are listed in **Supplementary Data Table 5**.

The cycling parameters were as follows: initial dissociation (95 °C, 2 mins) followed by 40 cycles of amplification and SYBR signal detection (95 °C dissociation, 5 seconds; 60 °C annealing, 10 seconds; followed by 72 °C extension, 30 seconds), with a final series of steps to generate a dissociation curve at the end of each run. Dissociation curve analysis was performed at the end of each run. qPCR data analysis was conducted by setting the fluorescence threshold (Ct values) at the linear phase of amplification. Gene expression levels were normalized to *YWHAZ* of the control conditions.

### Immunostaining of cultured human stem cells

Adherent cells were washed once with 1X PBS and fixed for 10 minutes in 4% paraformaldehyde at room temperature. Cells were then washed three times with 1X PBS and permeabilized and blocked for 1 hour at 4 °C in permeabilizing and blocking (PB) solution consisting of 0.1% Triton-X + 5% Donkey serum in 1×PBS . Cells were subsequently incubated at 4 °C with primary antibodies diluted in PB solution, including goat α-SOX2 (1:100, R&D Systems, AF2018), rabbit α-NANOG (1:200, Abcam, AB21624), goat α-SOX17 (15 µg/mL, R&D Systems AF1924), goat α-TBX6, (15 µg/mL, R&D Systems, AF4744), goat α-OTX2 (15 µg/mL, R&D Systems, AF1979), mouse α-SMAD2 (1:100, Thermo Fisher, MA5-45071), rabbit α-SMARCC1 (1:200, Abcam, ab172638), rabbit α-SMARCE1 (1:200, Thermo Fisher, MA5-35407), and rabbit α-JARID2 (1:1000, Abcam, ab192252), as indicated for each experiment. After three PBS washes, cells were incubated in the appropriate fluorescent secondary antibodies diluted 1:1000 in PB solution for 1 hour at 4 °C. Following two PBS washes, nuclei were counterstained with 0.2 μg/mL DAPI in PBS for 10 minutes at room temperature. Imaging was conducted on an Olympus FV3000 confocal microscope.

### Flow cytometry

hPSCs and hPSC-derived cells were dissociated into single-cell suspensions using Accutase for 5 minutes at 37 °C. Cell suspensions were diluted 10X in FACS Buffer containing 0.5% Bovine Serum Albumin and 2 mM EDTA, then pelleted at 300 x *g.* Intracellular staining was conducted using the Inside Stain Kit as per manufacturer’s instructions. Cells were stained with fluorophore-conjugated antibodies against NANOG (APC-conjugated, 1:25, Miltenyi, 130-120-704) and SOX2 (Brilliant Violet 421-conjugated, 1:20, BioLegend, 656114; or PE-conjugated, 1:5, BioLegend, 560291). Flow cytometry was performed on a Beckman Coulter CytoFlex analyzer (Stanford Stem Cell Institute FACS Core). For data analysis, cells were gated in FlowJo software based on forward and side scatter area parameters, followed by height and width parameters for doublet discrimination.

### Live-cell imaging

Live-cell imaging was performed using a Nikon ECLIPSE Ti2 inverted microscope equipped with a 10× Plan Apo λ 10× OFN25 DIC N1 objective (NA = 0.45) and a Photometrics Kinetix 10 MP back-illuminated sCMOS camera (6.5 μm pixel size). Automated image acquisition was controlled using NIS-Elements software. Cells were maintained in a humidified environmental chamber at 37 °C with 5% CO₂ throughout imaging (Tokai Hit). Images were acquired every 10 min using the YFP channel (excitation: 514 nm; emission detection: 532–556 nm) and the Cy5 channel (excitation: 640 nm; emission detection: 659–701 nm).

### Single-cell image analysis

Nuclear H2B-miRFP670nano3 images were used for cell segmentation and tracking. Background fluorescence was removed from these images in Fiji using the Subtract Background function with a rolling-ball radius of 50 pixels. Nuclei were segmented using the StarDist detector and tracked over time using the TrackMate plugin in Fiji. For each tracked nucleus, the mean YFP fluorescence intensity of all pixels within the StarDist-generated nuclear mask was measured from the corresponding raw YFP images (without background subtraction or intensity normalization) and used as the single-cell YFP intensity.

### Bulk RNA-sequencing and analysis

Cells were collected under the indicated experimental conditions, and two independent biological replicates were analyzed for each condition. Total RNA was extracted using the RNeasy Plus Mini Kit (Qiagen. 74134). RNA samples were submitted to Novogene for polyA enrichment library preparation and sequencing on an Illumina NovaSeq X Plus platform, generating 150-bp paired-end reads, with a target of 6 G raw data per sample.

Raw sequencing reads were trimmed using Trim Galore (v0.6.10). Transcript abundances were quantified using kallisto. For genome-wide coverage analysis, sequencing reads were trimmed using Trimmomatic (v0.39), with the parameters of LEADING:3 TRAILING:3 SLIDINGWINDOW:4:15 MINLEN:36. Then the trimmed reads were aligned to the hg38/GRch38 human reference genome using Bowtie2 and sorted using SAMtools (v1.9). The genome-wide coverage was calculated using BEDTools and normalized to counts per million mapped alignments (CPM) and converted to bigwig files by UCSC bedGraphToBigWig to visualize using IGV.

### Single-cell RNA-sequencing

Undifferentiated and differentiated hPSCs were dissociated into single-cell suspensions using Accutase at 37 °C. Single-cell gene-expression libraries were generated using the Chromium Fixed RNA Kit, Chromium Next GEM Single Cell Fixed RNA Sample Preparation Kit, and Chromium Next GEM Chip Q Single Cell Kit, according to the manufacturer’s recommendations.

Samples were processed using a multiplexed experimental design, with a target recovery of 8,000 cells per probe barcode. Library quality and fragment-size distributions were assessed using an Agilent Bioanalyzer with the High Sensitivity DNA kit. Libraries were sequenced on an Illumina NovaSeq 6000 platform.

### Computational analysis of single-cell RNA-sequencing data

#### Quality control

Raw sequencing reads were processed using Cell Ranger v7.0 (10x Genomics) for alignment, barcode demultiplexing, and unique molecular identifier (UMI) counting. The resulting gene expression matrices were analyzed using Scanpy (v1.10.2) in Python^152^. Low-quality cells were filtered out based on low transcript counts, high mitochondrial RNA fractions, or excessive UMI counts indicative of doublets^153^. Gene expression data were normalized using total count normalization, followed by logarithmic transformation.

#### Dimensionality reduction, integration and visualization

scRNA-seq analysis scripts used in this study are available at https://github.com/chansigit/quetal. We used scVI to account for multiple technical batches and biological replicates, which accepts the filtered gene expression matrices and generates a low-dimensional latent representation of the cells. This low dimensional representation is then integrated using Harmony^154^ to mitigate batch effects. Based on the integrated latent embedding of cells, a MDE (Minimum-Distortion Embedding)^155^ algorithm was employed to visualize the cell state transitions.

In these steps, highly variable genes were selected using Scanpy’s function “sc.pp.highly_variable_genes()” with min_mean=0.0125 and max_mean=4. Using the selected highly variable genes, 30-dimension scVI latent embeddings of cells were computed using scVI function “scvi.model.SCVI()” with default settings.

For the harmony integration, we adopted a GPU-implemented harmony algorithm (https://github.com/lilab-bcb/harmony-pytorch) to transform the latent embeddings using the following parameters: theta=2.0, ridge_lambda=1.0. The integration yields adjusted 30-dimensional latent embeddings.

For the MDE visualization of cell state transitions, we used the python package pymde 0.2.0. The comparisons of scRNA-seq gene expressions in specified groups were conducted using one-sided Wilcoxon rank-sum tests. P-value <0.05 was considered statistically significant.

### CUT&RUN

CUT&RUN was performed using CUT&RUN Assay Kit according to the manufacturer’s instructions. A total of 500,000 freshly isolated viable cells were performed per sample. Sequencing libraries were generated using NEBNext Multiplex Oligos for Illumina and NEBNext Ultra II DNA Library Prep with Sample Purification Beads. Library quality was assessed using Agilent Bioanalyzer. Libraries were sequenced on an Illumina NovaSeq 6000 platform.

### Computational analysis of CUT&RUN-sequencing data

Paired-end CUT&RUN sequencing reads were processed using a standardized computational pipeline. We used Trimmomatic (v0.39)^156^ to trim the paired-end CUT&RUN reads and used Bowtie2^157^ to align the trimmed reads to the human reference genome (GRCh38/hg38). Then we processed the aligned reads using SAMtools (v1.9), and Picard (v2.27.1)^158^ to remove PCR duplicates and reads with mapping quality scores below 1. To make the heatmap plots, we converted the filtered read pairs to BEDPE format using BEDTools^159^. We reconstructed each read pair as a single fragment spanning both reads.

Genome-wide treatment-pileup tracks were normalized to counts per million (CPM) using a scaling factor of (10^6^/N), where (N) is the number of retained, properly paired alignments per sample. MACS2^160^ treatment and local-lambda tracks were multiplied by this factor, restricted to standard chromosomes, clipped to hg38 bounds, sorted, and converted to bigWig format. Resulting tracks were restricted to standard chromosomes and converted to bigWig format and visualized using Integrative Genomics Viewer^161^. No smoothing was applied.

CUT&RUN signal was quantified from normalized bigWig tracks at promoters, defined as ±1 kb from annotated transcription start sites (TSS). Signal was calculated independently for each biological replicate and averaged within each condition. Scatter plots display log2-transformed mean signal in hPSCs and ectoderm. For heatmaps, replicate-averaged signal was summarized in 100-bp bins across ±10 kb from each TSS using EnrichedHeatmap^162^ and ComplexHeatmap^163^. Loci were ordered by the magnitude of the ectoderm-versus-hPSC change in JARID2 occupancy.

#### Definition of loci gaining JARID2 during ectoderm induction

Changes in JARID2 occupancy were quantified as ΔJARID2_Ecto = log2[(JARID2_Ectoderm+0.001)/(JARID2_hPSC+0.001)], using replicate-averaged normalized CUT&RUN signal. Loci were classified as gaining JARID2 when ΔJARID2_Ecto was >2 (>4-fold increase), ectoderm JARID2 signal was at or above the 60th percentile of the genome-wide signal distribution, and JARID2 increased in both biological replicates. For the *de novo* JARID2 categories used in these heatmaps, loci were additionally required to have low baseline JARID2 occupancy in hPSCs, defined as signal at or below the 80th percentile in each hPSC biological replicate. We set this ectoderm signal threshold to ensure that fold changes were not driven solely by very low, near-background signals.

#### Definition of loci where the gain of JARID2 during ectoderm induction is dependent on SMARCC1

To determine which ectoderm-induced *de novo* JARID2 loci were dependent on *SMARCC1*, JARID2 occupancy in control and *SMARCC1*-CRISPRi ectoderm cells was compared at the *de novo* loci defined above. Changes following *SMARCC1* CRISPRi were quantified as ΔJARID2_SMARCC1 = log2[(JARID2_SMARCC1-CRISPRi+0.001)/(JARID2_control+0.001)], using replicate-averaged normalized CUT&RUN signal. A *de novo* JARID2 locus was classified as SMARCC1-dependent when ΔJARID2_SMARCC1 was <-2 (>4-fold decrease) in JARID2 occupancy after *SMARCC1* CRISPRi, and JARID2 signal in control ectoderm cells was at or above the 70th percentile of the corresponding control-signal distribution. We set this 70th percentile threshold to ensure that the SMARCC1-dependent JARID2 locus was defined only at loci with robust pre-existing JARID2 occupancy in control ectoderm cells.

#### Definition of loci where JARID2 fails to be recruited upon ectoderm induction in SMARCC1-deficient cells

Changes in JARID2 occupancy were quantified using the same metric ΔJARID2_Ecto. Loci were classified as showing decreased JARID2 occupancy when ΔJARID2_Ecto was <-2 (>4-fold decrease).

### Perturb-seq

#### Dual-sgRNA library design and cloning

Dual-sgRNA elements were designed as described for direct-capture Perturb-seq constructs^117^, with both sgRNA constant regions carrying capture sequence 1 (TTGCTAGGACCGGCCTTAAAGC). Each element encoded one of three sgRNA pairs: two sgRNAs targeting distinct genes, one gene-targeting and one non-targeting sgRNA, or two non-targeting sgRNAs. Thirty-eight elements targeting selected chromatin regulators were synthesised as IDT eBlocks and assembled in an arrayed manner by NEBuilder Gibson assembly into pRS275/pJR101 (Addgene #187241) linearized with BstXI and BlpI, after which the pJR89 (Addgene #140096) cassette was inserted^117^.

#### Transduction and selection

CRISPRi hPSCs were transduced as described in the genome-wide screen at a multiplicity of infection of ∼0.1, with 3.8 × 10^6^ cells transduced per condition, giving an initial coverage of ∼10,000 cells per element. Media was changed 24 h after transduction. Transduced cells were selected with mTeSR containing 3 µg/mL puromycin for 2 days on Geltrex-coated plates. Cells were recovered without puromycin for 24 h and re-plated for differentiation.

#### Differentiation, reversion challenge, and collection

On day 6 post-transduction, cells were washed once with DMEM/F12 and then switched to ectoderm differentiation medium. Three perturbed populations were collected: (i) undifferentiated hPSCs; (ii) cells exposed to ectoderm media for 24 h; and (iii) cells exposed to ectoderm media for 24 h then challenged for commitment with 24 h of mTeSR exposure. Cells were dissociated, washed into PBS containing 0.04% BSA, FAC sorted for single cells, and resuspended at 1,200 cells/µL.

#### Single-cell capture and library preparation

Libraries were generated using the Chromium Next GEM Single Cell 5′ HT v2 kit with Cell Surface Protein and CRISPR Screening chemistry (10x Genomics, CG000513 Rev C), targeting 20,000 cells per lane and yielding ∼526 cells per element. The reverse transcription master mix was supplemented with the capture spike-in oligonucleotide oJR161 at 10 µM. Gene expression libraries were prepared by the standard 10x protocol with 11 cycles of amplification and dual indexing.

Guide barcode libraries were amplified from cleaned feature-barcode cDNA using a custom P5 primer (oKS738) and sample-specific indexed P7 primers (oKS739–oKS746) with 2× KAPA HiFi master mix, using 5 ng of template per 50 µL reaction. Before index PCR, the template was size-selected by double-sided SPRI to retain fragments of ∼200–300 bp: 0.7× beads were added and the supernatant retained, then beads were added to 1× and the captured material eluted in EB. Index PCR was performed for 20 cycles and products were cleaned with 1× SPRI. Gene expression and guide barcode libraries were pooled at a 9:1 molar ratio and sequenced on a NovaSeq X 25B flow cell.

### Quantification and statistical analysis

#### Genome-wide screen perturbation scoring

Read counts for each sgRNA were tabulated against the hCRISPRi-v2 top5 library^164^. A pseudocount of 1 was added to each sgRNA count, and sgRNAs with fewer than 250 total counts across all samples in the combined screen dataset (including those reported in Smolyar et al., submitted) were excluded, leaving 103,241 sgRNAs, including 1,894 non-targeting controls. For each of the three screens, a guide-level phenotype was calculated as the log_2_ ratio of sgRNA counts between the two sorted bins (high bin denoted as “+”, low bin denoted as “-“). Each ratio was oriented so that positive values identify genes required for the normal behavior of cells in that condition — NANOG expression in pluripotency, NANOG downregulation in ectoderm, and maintenance of NANOG silencing during commitment challenge.

- Undifferentiated hPSCs: log_2_(NANOG − / NANOG +)
- Ectoderm differentiation (24 h): log_2_(NANOG + / NANOG −)
- Ectoderm reversion challenge (24 h ectoderm inducing media → 24 h mTeSR): log_2_(NANOG + / NANOG −)

Guide-level phenotypes were normalized by subtracting the median phenotype of the non-targeting sgRNAs within the same sample. Gene-level phenotypes were generated from the mean of each gene’s three sgRNAs with the largest absolute phenotypes. A two-sided Mann-Whitney U test of these top three sgRNAs against all non-targeting sgRNAs was used to generate the *P* value for each gene. Only genes with at least three sgRNAs passing read count filtering were scored (18,642 genes). To provide a matched set of gene-level controls, 5,000 pseudo-genes were generated for each screen by drawing five non-targeting sgRNAs at random, and scoring them by the same workflow.

Hits were called separately for each screen using a combined score that accounts for both effect size and significance, score = |gene-level phenotype| × −log10(Mann-Whitney P). For a score threshold k, the false discovery rate was estimated as the expected number of null genes above k (the fraction of pseudo-genes with score > k, multiplied by the number of genes scored) divided by the observed number of genes with score > k. The hit threshold was set to the lowest k at which the estimated FDR was ≤ 5%. Genes above the threshold were classified as positive or negative regulators by the directionality of their phenotype. The threshold appears as a curved boundary on volcano plots (−log₁₀ P = k / |phenotype|). To identify genes specifically required for commitment rather than ectoderm differentiation itself, the 100 top-ranked positive hits by k from the 24 h ectoderm screen, representing genes required for NANOG downregulation, were excluded from the positive hits of the commitment screen.

### Perturb-seq analysis

#### Alignment and feature counting

Reads were aligned and counted with Cell Ranger count v9.0.1 (10x Genomics) against the GRCh38-2024-A human reference transcriptome, with gene expression and guide capture libraries processed together. Each sgRNA was defined in the feature reference, with the protospacer as the feature sequence and the adjacent upstream constant region as the search pattern on read 2.

#### sgRNA assignment

sgRNA capture reads were quantified with Cell Ranger v9.0.1 using a feature reference containing one entry per protospacer sequence and libraries from all eight lanes were combined with cellranger aggr. Guide calls were made separately for each lane and each sgRNA. For each sgRNA with ≥50 total UMIs in a lane, a Gaussian kernel density estimate (bandwidth 0.15) was fit to log(UMI + 1) values of cells with ≥1 UMI, and the first local minimum of the density was taken as the threshold separating background from true sgRNA expression. Cells with UMI counts at or above the threshold were called positive for that sgRNA. Because each construct encodes two sgRNAs, cells were assigned to a perturbation only if the set of called sgRNAs matched one of the designed sgRNA pairs. *Cell quality control and normalization.* Gene expression analysis was performed in Scanpy (v1.9.8). Genes detected in fewer than three cells were removed. Cells were retained if they had ≥2,000 detected genes, ≥12,000 total UMIs and ≤15% of UMIs from mitochondrial genes; cells in the bottom 1% of GAPDH expression were additionally removed as low-quality. Of 109,736 cells, 103,179 (94.0%) passed these filters (85.0–97.0% per sample), with a median of 8,920 genes and 55,342 UMIs per cell. Counts were normalized to 10,000 per cell and log-transformed; these values were used for gene-level expression plots and differential expression. For visualization, the 3,000 most highly variable genes were scaled (maximum value 10) and reduced by principal component analysis. UMAP embeddings were computed from a k-nearest-neighbor graph (k = 15) built on the top 30 principal components.

#### Pluripotency transcriptional signature

We constructed a module score^146^ to quantify the expression of pluripotency signature genes, which comprised *NANOG*, *FOXD3*, *GDF3*, *UTF1*, *TERT*, *PRDM14*, *DPPA3*, and *DPPA5*. This list of pluripotency genes was compiled from past studies by the International Stem Cell Initiative and other groups^165–167^.

### Animal husbandry

Mice were housed in HEPA-filtered microisolator caging systems in a temperature- and humidity-controlled environment (21.7-23.9°C; 30-70%) in an automated light-dark cycle room, with a 13-hour light and 11-hour dark period.

### Mouse embryo collection and *ex utero* culture

E5.75 embryos were obtained from timed matings of CD1 male and female mice. The presence of a vaginal plug in the female the following morning was denoted as embryonic day 0.5 (E0.5). Embryos were dissected from the uteri, and Reichert’s membrane was removed in M2 medium. The sex of embryos was not determined at the time of embryo collection.

Mouse embryo culture was performed as described previously^118^. Embryos were cultured at 37 °C and 5% CO2 incubator using either DMEM-Rat serum-Human serum medium (DRH) or DMEM-Rat serum medium (DR media). DRH medium consists of 25% DMEM (DMEM/F-12), 50% of rat serum, 25% of human serum, Penicillin-Streptomycin. DR medium consists of 50% Fluorobrite DMEM, 50% of rat serum, 1x GlutaMAX, and Penicillin-Streptomycin. Rat serum was collected in-house from male Sprague-Dawley rats (Strain Code: 400) aged 6 to 12 months, following the collection protocol^168^.

E5.75 embryos were treated with UNC1999 (10 μM)^103^, BRM014 (3 μM)^104^, or DMSO (vehicle control) in the culture media for the first 24 hours. Embryos were then washed five times with M2 medium and cultured for an additional 19-21 hours with culture media.

### Mouse embryo fixation and immunostaining

Embryos were fixed in 4% paraformaldehyde in PBS for 25 minutes at room temperature, washed three times in PBS, and followed by 25 minutes of permeabilization in PBS containing 0.3% Triton X-100 and 0.1 M glycine at room temperature. Embryos were blocked for 1 h in PBS containing 5% Normal donkey serum and 0.1% Tween 20 (blocking solution) and incubated with primary antibodies in blocking solution overnight at 4 °C. After three 10-minute washes in PBST (PBS with 0.1% Tween20), embryos were incubated with fluorescently conjugated Alexa Fluor secondary antibodies for 2 hours at room temperature in blocking solution. Embryos were washed 3 times for 10 minutes in PBST and were mounted in mounting solution (1:1 PBS/Glycerol). Primary antibodies used are SOX2 (1:300, R&D Systems, AF2018); NANOG (1:300, Abcam, ab80892). DAPI nuclear counterstaining was performed. Immunofluorescence images were processed and analyzed using Fiji.

### Co-Immunoprecipitation

#### Nuclear extraction

5x10^7^ cells were collected for each IP. For all buffers DTT, proteinase inhibitors (Complete protease inhibitor cocktail), phosphatase inhibitors, and sodium butyrate were added fresh. Cells were resuspended in 10 mL Buffer A (25 mM Hepes, pH 7.5, 25 mM KCl, 50 µM EDTA, 5 mM MgCl2, 10% glycerol, 0.1% NP-40, 1 mM DTT, 1X protease inhibitor, 1X phosphatase inhibitor, 10 mM sodium butyrate) and incubated on ice for 7 min. Nuclei were spun down at 1,500 rpm for 5 min at 4 °C. Nuclei were resuspended in another 5 mL of Buffer A, incubated on ice for 7 min, and centrifuged at 1,500 rpm for 5 min at 4 °C. Nuclei were then washed with 5 mL Buffer C (10 mM Hepes, pH 7.5, 100 mM KCl, 1 mM EDTA, 3 mM MgCl2, 10% glycerol, 1 mM DTT, 1X proteinase inhibitor, 1X phosphatase inhibitor, 10 mM sodium butyrate), and centrifuged at 1,500 rpm for 5 min at 4 °C. Nuclei were resuspended in 600 µL Buffer C, and 66 µL of 3M ammonium sulfate (1:10) was added dropwise to precipitate DNA. Nuclei were rotated at 4 °C for 2 hours, and DNA spun down by ultracentrifugation at 100,000 rpm for 11 min at 4 °C. The supernatant was added to 200 mg of solid ammonium sulfate (final concentration of 0.3 g/mL). Nuclear extract was incubated on ice for 20 min with mixing every 10 min, and then ultracentrifuged at 100,000 rpm for 15 min at 4 °C.

#### Immunoprecipitation

Precipitated nuclear protein was resuspended in 205 µL IP Buffer (20 mM Hepes, pH 7.5, 150 mM KCl, 1 mM EDTA, 1 mM MgCl2, 10% glycerol, 0.1% Triton X-100, 1 mM DTT, 1X protease inhibitor, 1X phosphatase inhibitor, 10 mM sodium butyrate), and the concentration was measured using the BCA Protein Assay kit (Thermo; A65453). Input was saved, and 300 ug protein lysate was used per IP. The lysate was diluted in IP buffer to 600 µL. For each IP, 50 µL Protein G Dynabeads (Thermo; 10003D) was placed on a magnet, supernatant removed, and resuspended in 500 µL PBS. 8 µg of primary antibody (anti-Brg1, Santa Cruz, H-10 or anti-Jarid2, CST, 13594S) were added to the beads, and rotated for 15 min at room temperature. Beads were washed 3 times with PBS, and once with IP Buffer. Nuclear extract was added to the washed beads and incubated overnight at 4 °C with rotation. After the overnight incubation, beads were washed 5 times with IP buffer containing 300 mM KCl. After the final wash, all of the buffer was removed and protein was eluted with 60 µL of 1.1X sample buffer (4X NuPage LDS loading buffer, Life Technologies, NP0007) containing 5% ß-mercaptoethanol. The beads were vortexed and boiled for 5 min.

### Mass spectrometry

BRG1 and control IgG immunoprecipitates were submitted to the Taplin Mass Spectrometry Facility at Harvard Medical School for liquid chromatography-tandem mass spectrometry (LC-MS/MS) analysis. 50 µL of 50mM ammonium bicarbonate with 10% acetonitrile was added to the dry tubes containing the TCA precipitated protein and gently vortexed. 10 µL (20 ng/µL) of modified sequencing-grade trypsin (Promega, Madison, WI) was spiked into the solutions and the samples were placed in a 37°C room overnight. Samples were acidified by spiking in 5ul 20% formic acid solution and then desalted by STAGE tip^169^. On the day of analysis the samples were reconstituted in 10 µl of HPLC solvent A (2.5% acetonitrile, 0.1% formic acid). A nano-scale reverse-phase HPLC capillary column was created by packing 2.6 µm C18 spherical silica beads into a fused silica capillary (100 µm inner diameter x ∼30 cm length) with a flame-drawn tip^170^. After equilibrating the column each sample was loaded via a Thermo EASY-LC (Thermo Fisher Scientific, Waltham, MA). A gradient was formed and peptides were eluted with increasing concentrations of solvent B (90% acetonitrile, 0.1% formic acid). As peptides eluted they were subjected to electrospray ionization and then entered into an Orbitrap Fusion Lumos mass spectrometer (Thermo Fisher Scientific). Peptides were detected, isolated, and fragmented to produce a tandem mass spectrum of specific fragment ions for each peptide. Peptide sequences (and hence protein identity) were determined by matching protein databases with the acquired fragmentation pattern using Sequest software (Thermo Fisher Scientific)^171^. All databases include a reversed version of all the sequences and the data was filtered to between a one and two percent peptide false discovery rate.

### Western blotting

10 µL of the IP eluate was electrophoresed on a 4-12% NuPage Bis-Tris protein gel alongside 2% Input. Gels were transferred overnight on ice in NuPage Transfer Buffer containing 10% methanol. Blots were blocked with 5% non-fat milk in 1X PBST for 1 hour, incubated with primary antibody overnight (anti-Brg1, Santa Cruz, H-10, 1:200 or anti-Jarid2, CST, 13594S, 1:1,000) in blocking buffer. Blots were then washed 3 times with 1X PBST, incubated with secondary antibody (anti-mouse (Thermo, 62-6820, 1:5,000) or anti-rabbit (Thermo, 31460, 1:5,000 or Rockland, 18-8816-31, 1:1,000) for 1 hour at room temperature in blocking buffer. They were then washed three times with 1X PBST and imaged using Immobilon Forte Western HRP substrate (Millipore; WBLUF).

For mass spectrometry, 10 µg of anti-Brg1 antibody (Santa Cruz, H-10) was added to the Protein G Dynabeads for the 15 min incubation at room temperature, followed by 1 wash with 1 mL PBS and 2 washes with 1 mL Conjugation buffer (20 mM sodium phosphate, pH 7, 150 mM sodium chloride) each. Beads were then crosslinked by incubating with 250 µL of 5 mM BS3 in Conjugation Buffer for exactly 30 min at room temperature with rotation. The crosslinking reaction was quenched with 12.5 µL Tris pH 7.5 and rotated at room temperature for 15 min. Beads were then washed once with PBS and two times with IP Buffer before the nuclear extract was added for overnight incubation at 4 °C. Following the 5 washes with IP Buffer, the beads were washed twice in IP buffer without glycerol or Triton X-100. Proteins were eluted by resuspending beads in 50 µL 0.1 M glycine-HCl, pH 2.5 and then incubating for 30 min at 37 °C, with shaking at 900 rpm. The supernatant was then transferred to a tube on ice containing 5 µL 1M Tris, pH 8 (1:10) to neutralize. This elution was repeated once more. Protein was then precipitated by adding 1:4 v/v of trichloroacetic acid (TCA) and incubating overnight on ice. Protein was then centrifuged at 16,000xg for 15 min at 4 °C, and the pellet was washed two times with 200 µL ice-cold acetone. After the second wash, the pellet was air dried and washed twice with 1 mL each of ice-cold methanol. Pellets were stored at -80 °C, and then sent to Harvard MS Core for mass spectrometry.

### Proximity ligation assay

Proximity ligation assays were performed using the Duolink® In Situ Red Starter Kit Mouse/Rabbit according to the manufacturer’s instructions. Briefly, cells were fixed, permeabilized, and blocked with Duolink Blocking Solution, followed by incubation with rabbit and mouse primary antibodies against the indicated proteins. After washing, cells were incubated with Duolink PLA probes (anti-rabbit PLUS and anti-mouse MINUS) for 1 hour at 37 °C. Ligation was performed for 30 minutes at 37 °C, followed by amplification using the red fluorescence detection reagents for 100 minutes at 37 °C. Cells were subsequently washed and mounted with DAPI-containing mounting medium. PLA signals were visualized as red fluorescent puncta by the same fluorescence microscope as described in the immunostaining section.

## Materials availability

All materials will be made freely available upon request and the completion of applicable Material Transfer Agreements.

## Data and code availability

Bulk-population RNA-sequencing, single-cell RNA-sequencing, and CUT&RUN datasets generated in this study have been deposited in the NCBI Sequence Read Archive under accession number PRJNA1543656. The datasets can be accessed by reviewers using the following link: https://dataview.ncbi.nlm.nih.gov/object/PRJNA1543656?reviewer=rtcio27rgfh1kmg2ckdcconcis. scRNA-seq analysis scripts used in this study are available at https://github.com/chansigit/quetal.

## Materials

| **Reagent or Resource** | **Source** | **Identifier** |
|---|---|---|
| **Antibodies** |  |  |
| Human α-NANOG-APC, for intracellular flow cytometry | Miltenyi | 130-120-704 |
| Mouse α-SOX2-Brilliant Violet 421, for intracellular flow cytometry | BioLegend | 656114 |
| Mouse α-SOX2-PE, for intracellular flow cytometry | BD Biosciences | 560291 |
| Goat α-SOX2, for immunostaining of both cultured human cells and mouse embryos | R&D Systems | AF2018 |
| Rabbit α-NANOG, for immunostaining of cultured human cells | Abcam | AB21624 |
| Rabbit α-NANOG, for immunostaining of mouse embryos | Abcam | ab80892 |
| Goat α-SOX17, for immunostaining | R&D Systems | AF1924 |
| Goat α-TBX6, for immunostaining | R&D Systems | AF4744 |
| Goat α-OTX2, for immunostaining | R&D Systems | AF1979 |
| Mouse α-SMAD2, for immunostaining | Thermo Fisher | MA5-45071 |
| Rabbit α-SMARCC1, for immunostaining | Abcam | ab172638 |
| Rabbit α-SMARCE1, for immunostaining | Thermo Fisher | MA5-35407 |
| Rabbit α-JARID2, for immunostaining | Abcam | ab192252 |
| Rabbit α-H3K27me3, for CUT&RUN | Cell Signaling Technology | 9733 |
| Rabbit α-JARID2, for CUT&RUN, Western Blotting and co-immunoprecipitation | Cell Signaling Technology | 13594S |
| Rabbit α-EZH2, for CUT&RUN | Cell Signaling Technology | 5246S |
| Rabbit α-SMARCC1, for CUT&RUN | Cell Signaling Technology | 11956S |
| Rabbit α-MTF2, for CUT&RUN | Proteintech | 16208-1-AP |
| Mouse α-BRG1, for Western Blotting and co-immunoprecipitation | Santa Cruz Biotechnology | sc-374197 |
| Mouse IgG isotype control, for co-immunoprecipitation | Santa Cruz Biotechnology | sc-2025 |
| Rabbit IgG Isotype control, for co-immunoprecipitation | Cell Signaling Technology | 3900S |
| Goat anti-Mouse IgM (Heavy chain) Secondary Antibody | Thermo | 62-6820 |
| Goat anti-Rabbit IgG (H+L) Secondary Antibody | Thermo | 31460 |
| Rabbit α-JARID2, for PLA | Invitrogen | 711445 |
| Mouse α-BRG1 (H10), for PLA | Santa Cruz Biotechnology | sc-374197 |
| Donkey anti-goat Alexa 647 | Thermo Fisher | A21447 |
| Donkey anti-mouse Alexa 555 | Thermo Fisher | A32773 |
| Donkey anti-mouse Alexa 647 | Thermo Fisher | A31571 |
| Donkey anti-rabbit Alexa 555 | Thermo Fisher | A-31572 |
| Donkey anti-rabbit Alexa 647 | Jackson ImmunoResearch | 711-607-003 |
| Donkey anti-goat Alexa 488 | Thermo Fisher | A32814 |
| **Chemicals, peptides, and recombinant proteins** |  |  |
| mTeSR medium | STEMCELL Technologies | 100-0276 |
| Penicillin/streptomycin | Thermo Fisher Scientific | 15-140-122 |
| Geltrex LDEV-Free, hESC-Qualified, Reduced Growth Factor Basement Membrane Matrix | Thermo Fisher Scientific | A1413302 |
| Versene | Thermo Fisher Scientific | 15040066 |
| Accutase | Thermo Fisher Scientific | 00-4555-56 |
| Bovine serum albumin solution | Sigma | A1595 |
| DMEM/F12 + GlutaMAX | Thermo Fisher | 10565042 |
| IMDM + GlutaMAX | Thermo Fisher | 31980-097 |
| F12 + GlutaMAX | Thermo Fisher | 31765-092 |
| Polyvinyl alcohol | Sigma | P8136-250G |
| Paraformaldehyde | Electron Microscopy Sciences | 15714S |
| Chemically defined lipid concentrate | Thermo Fisher | 11905-031 |
| 1-thioglycerol (monothioglycerol) | Sigma | M6145-100ML |
| Recombinant human insulin | Sigma | 11376497001 |
| Human transferrin | Sigma | 10652202001 |
| Fetal Bovine Serum Premium Select | Atlanta Biologicals | S11550H |
| Puromycin | Sigma | P8833 |
| Blasticidin | Thermo Fisher | A1113903 |
| C59 | Tocris | 5148 |
| A-83-01 | Tocris | 2939 |
| Trametinib (GSK1120212) | Cellagen Technology | C4112-5 |
| LDN193189 | MedChem Express | HY-12071 |
| Activin A | R&D Systems | 338-AC-050 |
| FGF2 | R&D Systems | 233-FB-01M |
| CHIR99021 | Tocris | 4423 |
| A-196 | Tocris | 6167 |
| UNC1999 | Selleck Chemicals | S7165 |
| A-395 | MedChem Express | HY-101512 |
| A-366 | Tocris | 5163 |
| EED226 | Selleck Chemicals | S8496 |
| GSK-LSD-1 | Tocris | 5361 |
| OICR-9429 | Tocris | 5267 |
| RG108 | PeproTech | 4822608 |
| UNC0638 | Tocris | 4343 |
| BRM014 | MedChem Express | HY-119374 |
| ACBI1 | MedChem Express | HY-128359 |
| DAPI | Thermo Fisher | D3571 |
| Triton X-100 | Sigma | X100-500ML |
| PBS, pH 7.4 | Thermo Fisher | 10010049 |
| EDTA | Thermo Fisher | AM9261 |
| M2 medium | Sigma | M7167 |
| Rat serum | N/A | Collected in-house from male Sprague-Dawley rats |
| Human serum | Sigma | H4522 |
| Fluorobrite DMEM | Thermo Fisher | A1896701 |
| GlutaMAX | Thermo Fisher | 35050061 |
| Complete protease inhibitor cocktail | Sigma | 11697498001 |
| PhosSTOP | Roche | 4906837001 |
| Protein G Dynabeads | Thermo | 10003D |
| NuPage LDS loading buffer | Life Technologies | NP0007 |
| Donkey Serum | Sigma-Aldrich | D9663 |
| **Critical commercial assays** |  |  |
| RNeasy Plus Mini Kit | Qiagen | 74134 |
| High-Capacity cDNA Reverse Transcription Kit | Applied Biosystems | 4368814 |
| SensiFAST SYBR Lo-ROX Kit | Bioline | BIO-94050 |
| Chromium Fixed RNA Kit, Human Transcriptome | 10x Genomics | 1000476 |
| Chromium Next GEM Single Cell Fixed RNA Sample Preparation Kit | 10x Genomics | 1000414 |
| Chromium Next GEM Chip Q Single Cell Kit | 10x Genomics | 1000422 |
| Inside Stain Kit, for intracellular flow cytometry | Miltenyi Biotec | 130-090-477 |
| CUT&RUN Assay Kit | Cell Signaling Technology | 86652 |
| NEBNext Multiplex Oligos for Illumina | New England Biolabs | E7600S |
| NEBNext Ultra II DNA Library Prep with Sample Purification Beads | New England Biolabs | E7103S |
| Duolink® In Situ Red Starter Kit Mouse/Rabbit | Sigma | DUO92101 |
| BCA Protein Assay kit | Thermo | A65453 |
| LIVE/DEAD Fixable Near-IR Dead Cell Stain | Thermo | L10119 |
| Lipofectamine 3000 Transfection Reagent | Thermo | L3000015 |
| **Experimental models: cell lines** |  |  |
| H1 hPSCs | WiCell | WA01 |
| H9 hPSCs | WiCell | WA09 |
| H1 *AAVS1-CAG-ZIM3 KRAB-dCas9-P2A-mCherry* hPSCs | N/A | This study |
| H9 *NANOG-T2A-YFP; CMV-H2B-miRFP670nano3* hPSCs | N/A | This study |
| CD1 mice | Charles River | 022 |
| Sprague-Dawley rats | Charles River | 400 |
| **Oligonucleotides** |  |  |
| sgRNA sequence for CRISPRi | See **Supplementary Data Table 4** |  |
| Primers for qPCR | See **Supplementary Data Table 5** |  |
| **Software and algorithms** |  |  |
| ImageJ/Fiji | <sup>172</sup> | https://imagej.net/software/fiji/ |
| FastQC | <sup>173</sup> | http://www.bioinformatics.babraham.ac.uk/projects/fastqc/ |
| Trim Galore | <sup>174</sup> | http://www.bioinformatics.babraham.ac.uk/projects/trim_galore/ |
| Bowtie2 | <sup>157</sup> |  |
| DESeq2 | <sup>175</sup> |  |
| SAMtools | <sup>158</sup> |  |
| BEDTools | <sup>159</sup> |  |

## REFERENCES

1 Ferrell, J. E. & Xiong, W. Bistability in cell signaling: How to make continuous processes discontinuous, and reversible processes irreversible. Chaos 11, 227–236, doi:10.1063/1.1349894 (2001).

2 Slack, J. M. W. From egg to embryo : regional specification in early development. 2nd edn, (Cambridge University Press, 1991).

3 Gilbert, S. F. Developmental biology. 6th edn, (Sinauer Associates, 2000).

4 Rothenberg, E. V. T cell lineage commitment: identity and renunciation. J Immunol 186, 6649–6655 (2011).

5 Martinez Arias, A., Nichols, J. & Schroter, C. A molecular basis for developmental plasticity in early mammalian embryos. Development 140, 3499–3510, doi:10.1242/dev.091959 (2013).

6 Mehta, A. & Stanger, B. Z. Lineage Plasticity: The New Cancer Hallmark on the Block. Cancer Res 84, 184–191, doi:10.1158/0008-5472.CAN-23-1067 (2024).

7 Tamkun, J. W. et al. brahma: a regulator of Drosophila homeotic genes structurally related to the yeast transcriptional activator SNF2/SWI2. Cell 68, 561–572, doi:10.1016/0092-8674(92)90191-e (1992).

8 Shao, Z. et al. Stabilization of chromatin structure by PRC1, a Polycomb complex. Cell 98, 37–46, doi:10.1016/S0092-8674(00)80604-2 (1999).

9 Francis, N. J., Saurin, A. J., Shao, Z. & Kingston, R. E. Reconstitution of a functional core polycomb repressive complex. Mol Cell 8, 545–556, doi:10.1016/s1097-2765(01)00316-1 (2001).

10 Kadoch, C. et al. Dynamics of BAF-Polycomb complex opposition on heterochromatin in normal and oncogenic states. Nat Genet 49, 213–222, doi:10.1038/ng.3734 (2017).

11 Kia, S. K., Gorski, M. M., Giannakopoulos, S. & Verrijzer, C. P. SWI/SNF mediates polycomb eviction and epigenetic reprogramming of the INK4b-ARF-INK4a locus. Mol Cell Biol 28, 3457–3464, doi:10.1128/MCB.02019-07 (2008).

12 Kadoch, C. et al. Proteomic and bioinformatic analysis of mammalian SWI/SNF complexes identifies extensive roles in human malignancy. Nat Genet 45, 592–601, doi:10.1038/ng.2628 (2013).

13 Kondo, M. et al. Cell-fate conversion of lymphoid-committed progenitors by instructive actions of cytokines. Nature 407, 383–386 (2000).

14 Vopalensky, P., Pralow, S. & Vastenhouw, N. L. Reduced expression of the Nodal co-receptor Oep causes loss of mesendodermal competence in zebrafish. Development 145, doi:10.1242/dev.158832 (2018).

15 Zhang, J. A., Mortazavi, A., Williams, B. A., Wold, B. J. & Rothenberg, E. V. Dynamic Transformations of Genome-wide Epigenetic Marking and Transcriptional Control Establish T Cell Identity. Cell 149, 467–482 (2012).

16 Dubois, A. et al. H3K9 tri-methylation at Nanog times differentiation commitment and enables the acquisition of primitive endoderm fate. Development 149, doi:10.1242/dev.201074 (2022).

17 Feldman, N. et al. G9a-mediated irreversible epigenetic inactivation of Oct-3/4 during early embryogenesis. Nature Cell Biology 8, 188–194 (2006).

18 Hamilton, W. B. et al. Dynamic lineage priming is driven via direct enhancer regulation by ERK. Nature 575, 355–360, doi:10.1038/s41586-019-1732-z (2019).

19 Blanco, M. A. et al. Chromatin-state barriers enforce an irreversible mammalian cell fate decision. Cell Rep 37, 109967, doi:10.1016/j.celrep.2021.109967 (2021).

20 Tapscott, S. J. The circuitry of a master switch: Myod and the regulation of skeletal muscle gene transcription. Development 132, 2685–2695, doi:10.1242/dev.01874 (2005).

21 Alon, U. Network motifs: theory and experimental approaches. Nat Rev Genet 8, 450–461, doi:10.1038/nrg2102 (2007).

22 Davidson, E. H. Emerging properties of animal gene regulatory networks. Nature 468, 911–920, doi:10.1038/nature09645 (2010).

23 Wagner, D. E. & Klein, A. M. Lineage tracing meets single-cell omics: opportunities and challenges. Nat Rev Genet 21, 410–427, doi:10.1038/s41576-020-0223-2 (2020).

24 Ettensohn, C. A. & McClay, D. R. Cell lineage conversion in the sea urchin embryo. Dev Biol 125, 396–409, doi:10.1016/0012-1606(88)90220-5 (1988).

25 Henry, J. J., Amemiya, S., Wray, G. A. & Raff, R. A. Early inductive interactions are involved in restricting cell fates of mesomeres in sea urchin embryos. Dev Biol 136, 140–153, doi:10.1016/0012-1606(89)90137-1 (1989).

26 Khaner, O. & Wilt, F. Interactions of different vegetal cells with mesomeres during early stages of sea urchin development. Development 112, 881–890, doi:10.1242/dev.112.3.881 (1991).

27 Heasman, J., Snape, A., Smith, J. & Wylie, C. C. Single cell analysis of commitment in early embryogenesis. J Embryol Exp Morphol 89 **Suppl**, 297–316 (1985).

28 Rossant, J. & Lis, W. T. Potential of isolated mouse inner cell masses to form trophectoderm derivatives in vivo. Dev Biol 70, 255–261, doi:10.1016/0012-1606(79)90022-8 (1979).

29 Grabarek, J. B. et al. Differential plasticity of epiblast and primitive endoderm precursors within the ICM of the early mouse embryo. Development 139, 129–139, doi:10.1242/dev.067702 (2012).

30 Pedersen, R. A., Wu, K. & Balakier, H. Origin of the inner cell mass in mouse embryos: cell lineage analysis by microinjection. Dev Biol 117, 581–595, doi:10.1016/0012-1606(86)90327-1 (1986).

31 Desai, A. R. & McConnell, S. K. Progressive restriction in fate potential by neural progenitors during cerebral cortical development. Development 127, 2863–2872, doi:10.1242/dev.127.13.2863 (2000).

32 Carletti, B., Grimaldi, P., Magrassi, L. & Rossi, F. Specification of cerebellar progenitors after heterotopic-heterochronic transplantation to the embryonic CNS in vivo and in vitro. J Neurosci 22, 7132–7146, doi:10.1523/JNEUROSCI.22-16-07132.2002 (2002).

33 Oberst, P. et al. Temporal plasticity of apical progenitors in the developing mouse neocortex. Nature 573, 370–374, doi:10.1038/s41586-019-1515-6 (2019).

34 van Es, J. H. et al. Dll1+ secretory progenitor cells revert to stem cells upon crypt damage. Nature Cell Biology 14, 1099–1104 (2012).

35 Tetteh, P. W. et al. Replacement of Lost Lgr5-Positive Stem Cells through Plasticity of Their Enterocyte-Lineage Daughters. Cell Stem Cell 18, 203–213, doi:10.1016/j.stem.2016.01.001 (2016).

36 Nakagawa, T., Sharma, M., Nabeshima, Y., Braun, R. E. & Yoshida, S. Functional hierarchy and reversibility within the murine spermatogenic stem cell compartment. Science 328, 62–67, doi:10.1126/science.1182868 (2010).

37 Jokhai, R. T. et al. Two parallel neural ectoderm progenitors contribute to the developing brain. Nat Neurosci, doi:10.1038/s41593-026-02433-7 (2026).

38 Valcourt, J. R. et al. Modulating mesendoderm competence during human germ layer differentiation. Cell Rep 37, 109990, doi:10.1016/j.celrep.2021.109990 (2021).

39 Jaremko, K. L. & Marikawa, Y. Regulation of developmental competence and commitment towards the definitive endoderm lineage in human embryonic stem cells. Stem Cell Res 10, 489–502, doi:10.1016/j.scr.2012.04.002 (2013).

40 Loh, K. M. et al. Efficient Endoderm Induction from Human Pluripotent Stem Cells by Logically Directing Signals Controlling Lineage Bifurcations. Cell Stem Cell 14, 237–252 (2014).

41 Gunne-Braden, A. et al. GATA3 Mediates a Fast, Irreversible Commitment to BMP4-Driven Differentiation in Human Embryonic Stem Cells. Cell Stem Cell 26, 693–706 e699, doi:10.1016/j.stem.2020.03.005 (2020).

42 Gilbert, L. A. et al. Genome-Scale CRISPR-Mediated Control of Gene Repression and Activation. Cell 159, 647–661, doi:10.1016/j.cell.2014.09.029 (2014).

43 Rosen, B. P. et al. Parallel genome-scale CRISPR-Cas9 screens uncouple human pluripotent stem cell identity versus fitness. Nat Commun 15, 8966, doi:10.1038/s41467-024-53284-4 (2024).

44 Betschinger, J. et al. Exit from pluripotency is gated by intracellular redistribution of the bHLH transcription factor Tfe3. Cell 153, 335–347 (2013).

45 Li, Q. V. et al. Genome-scale screens identify JNK-JUN signaling as a barrier for pluripotency exit and endoderm differentiation. Nature Genetics 33, 285, doi:10.1038/s41588-019-0408-9 (2019).

46 Li, S. et al. Genetic and Chemical Screenings Identify HDAC3 as a Key Regulator in Hepatic Differentiation of Human Pluripotent Stem Cells. Stem Cell Reports 11, 22–31, doi:10.1016/j.stemcr.2018.05.001 (2018).

47 Xu, J. et al. Genome-wide CRISPR screen identifies ZIC2 as an essential gene that controls the cell fate of early mesodermal precursors to human heart progenitors. Stem Cells 38, 741–755, doi:10.1002/stem.3168 (2020).

48 Wu, D. et al. Dual genome-wide coding and lncRNA screens in neural induction of induced pluripotent stem cells. Cell Genom 2, doi:10.1016/j.xgen.2022.100177 (2022).

49 Xu, N. et al. Genome-wide CRISPR screen identifies Menin and SUZ12 as regulators of human developmental timing. Nat Cell Biol 27, 1411–1421, doi:10.1038/s41556-025-01751-5 (2025).

50 Simon, J. A. & Kingston, R. E. Mechanisms of polycomb gene silencing: knowns and unknowns. Nat Rev Mol Cell Biol 10, 697–708, doi:10.1038/nrm2763 (2009).

51 Margueron, R. & Reinberg, D. The Polycomb complex PRC2 and its mark in life. Nature 469, 343–349, doi:10.1038/nature09784 (2011).

52 Laugesen, A., Hojfeldt, J. W. & Helin, K. Molecular Mechanisms Directing PRC2 Recruitment and H3K27 Methylation. Mol Cell 74, 8–18, doi:10.1016/j.molcel.2019.03.011 (2019).

53 Schuettengruber, B., Bourbon, H. M., Di Croce, L. & Cavalli, G. Genome Regulation by Polycomb and Trithorax: 70 Years and Counting. Cell 171, 34–57, doi:10.1016/j.cell.2017.08.002 (2017).

54 Deevy, O. & Bracken, A. P. PRC2 functions in development and congenital disorders. Development 146, doi:10.1242/dev.181354 (2019).

55 Surface, L. E., Thornton, S. R. & Boyer, L. A. Polycomb group proteins set the stage for early lineage commitment. Cell Stem Cell 7, 288–298, doi:10.1016/j.stem.2010.08.004 (2010).

56 Blackledge, N. P. & Klose, R. J. The molecular principles of gene regulation by Polycomb repressive complexes. Nat Rev Mol Cell Biol 22, 815–833, doi:10.1038/s41580-021-00398-y (2021).

57 Piunti, A. & Shilatifard, A. The roles of Polycomb repressive complexes in mammalian development and cancer. Nat Rev Mol Cell Biol 22, 326–345, doi:10.1038/s41580-021-00341-1 (2021).

58 van Mierlo, G., Veenstra, G. J. C., Vermeulen, M. & Marks, H. The Complexity of PRC2 Subcomplexes. Trends Cell Biol 29, 660–671, doi:10.1016/j.tcb.2019.05.004 (2019).

59 Guo, Y., Zhao, S. & Wang, G. G. Polycomb Gene Silencing Mechanisms: PRC2 Chromatin Targeting, H3K27me3 ‘Readout’, and Phase Separation-Based Compaction. Trends Genet 37, 547–565, doi:10.1016/j.tig.2020.12.006 (2021).

60 Kwon, H., Imbalzano, A. N., Khavari, P. A., Kingston, R. E. & Green, M. R. Nucleosome disruption and enhancement of activator binding by a human SW1/SNF complex. Nature 370, 477–481, doi:10.1038/370477a0 (1994).

61 Euskirchen, G., Auerbach, R. K. & Snyder, M. SWI/SNF chromatin-remodeling factors: multiscale analyses and diverse functions. J Biol Chem 287, 30897–30905, doi:10.1074/jbc.R111.309302 (2012).

62 Ho, L. & Crabtree, G. R. Chromatin remodelling during development. Nature 463, 474–484, doi:10.1038/nature08911 (2010).

63 Gourisankar, S., Krokhotin, A., Wenderski, W. & Crabtree, G. R. Context-specific functions of chromatin remodellers in development and disease. Nat Rev Genet, doi:10.1038/s41576-023-00666-x (2023).

64 Clapier, C. R., Iwasa, J., Cairns, B. R. & Peterson, C. L. Mechanisms of action and regulation of ATP-dependent chromatin-remodelling complexes. Nat Rev Mol Cell Biol 18, 407–422, doi:10.1038/nrm.2017.26 (2017).

65 Eustermann, S., Patel, A. B., Hopfner, K. P., He, Y. & Korber, P. Energy-driven genome regulation by ATP-dependent chromatin remodellers. Nat Rev Mol Cell Biol 25, 309–332, doi:10.1038/s41580-023-00683-y (2024).

66 Schick, S. et al. Acute BAF perturbation causes immediate changes in chromatin accessibility. Nat Genet 53, 269–278, doi:10.1038/s41588-021-00777-3 (2021).

67 Martin, B. J. E. et al. Global identification of SWI/SNF targets reveals compensation by EP400. Cell 186, 5290–5307 e5226, doi:10.1016/j.cell.2023.10.006 (2023).

68 Wilson, B. G. & Roberts, C. W. SWI/SNF nucleosome remodellers and cancer. Nat Rev Cancer 11, 481–492, doi:10.1038/nrc3068 (2011).

69 Nakayama, R. T. et al. SMARCB1 is required for widespread BAF complex-mediated activation of enhancers and bivalent promoters. Nat Genet 49, 1613–1623, doi:10.1038/ng.3958 (2017).

70 Barisic, D., Stadler, M. B., Iurlaro, M. & Schubeler, D. Mammalian ISWI and SWI/SNF selectively mediate binding of distinct transcription factors. Nature 569, 136–140, doi:10.1038/s41586-019-1115-5 (2019).

71 Ahmad, K., Brahma, S. & Henikoff, S. Epigenetic pioneering by SWI/SNF family remodelers. Mol Cell 84, 194–201, doi:10.1016/j.molcel.2023.10.045 (2024).

72 Kadoch, C. & Crabtree, G. R. Mammalian SWI/SNF chromatin remodeling complexes and cancer: Mechanistic insights gained from human genomics. Sci Adv 1, e1500447, doi:10.1126/sciadv.1500447 (2015).

73 Hemmati-Brivanlou, A. & Melton, D. Vertebrate embryonic cells will become nerve cells unless told otherwise. Cell 88, 13–17, doi:10.1016/s0092-8674(00)81853-x (1997).

74 Stern, C. D. Neural induction: old problem, new findings, yet more questions. Development 132, 2007–2021, doi:10.1242/dev.01794 (2005).

75 De Robertis, E. M. & Kuroda, H. Dorsal-ventral patterning and neural induction in Xenopus embryos. Annu Rev Cell Dev Biol 20, 285–308, doi:10.1146/annurev.cellbio.20.011403.154124 (2004).

76 Harland, R. & Gerhart, J. Formation and function of Spemann’s organizer. Annu Rev Cell Dev Biol 13, 611–667, doi:10.1146/annurev.cellbio.13.1.611 (1997).

77 Schier, A. F. & Talbot, W. S. Molecular genetics of axis formation in zebrafish. Annu Rev Genet 39, 561–613 (2005).

78 Li, L. et al. Location of transient ectodermal progenitor potential in mouse development. Development 140, 4533–4543 (2013).

79 Hart, A. H., Hartley, L., Ibrahim, M. & Robb, L. Identification, cloning and expression analysis of the pluripotency promoting Nanog genes in mouse and human. Dev Dyn 230, 187–198 (2004).

80 Hoffman, J. A., Wu, C.-I. & Merrill, B. J. Tcf7l1 prepares epiblast cells in the gastrulating mouse embryo for lineage specification. Development 140, 1665–1675 (2013).

81 Greber, B. et al. FGF signalling inhibits neural induction in human embryonic stem cells. EMBO J 30, 4874–4884, doi:10.1038/emboj.2011.407 (2011).

82 Vallier, L. et al. Activin/Nodal signalling maintains pluripotency by controlling Nanog expression. Development 136, 1339–1349, doi:10.1242/dev.033951 (2009).

83 Pan, G. & Thomson, J. A. Nanog and transcriptional networks in embryonic stem cell pluripotency. Cell Res 17, 42–49, doi:10.1038/sj.cr.7310125 (2007).

84 Wang, Z., Oron, E., Nelson, B., Razis, S. & Ivanova, N. Distinct lineage specification roles for NANOG, OCT4, and SOX2 in human embryonic stem cells. Cell Stem Cell 10, 440–454, doi:10.1016/j.stem.2012.02.016 (2012).

85 Ludwig, T. E. et al. Feeder-independent culture of human embryonic stem cells. Nat Methods 3, 637–646 (2006).

86 Xu, R. H. et al. NANOG is a direct target of TGFbeta/activin-mediated SMAD signaling in human ESCs. Cell Stem Cell 3, 196–206, doi:10.1016/j.stem.2008.07.001 (2008).

87 Yu, P., Pan, G., Yu, J. & Thomson, J. A. FGF2 sustains Nanog and switches the outcome of BMP4-induced human embryonic stem cell differentiation. Cell Stem Cell 8, 326–334 (2011).

88 Vallier, L., Alexander, M. & Pedersen, R. A. Activin/Nodal and FGF pathways cooperate to maintain pluripotency of human embryonic stem cells. J Cell Sci 118, 4495–4509 (2005).

89 Loh, K. M. et al. Mapping the Pairwise Choices Leading from Pluripotency to Human Bone, Heart, and Other Mesoderm Cell Types. Cell 166, 451–467, doi:10.1016/j.cell.2016.06.011 (2016).

90 Martin, R. M. et al. Improving the safety of human pluripotent stem cell therapies using genome-edited orthogonal safeguards. Nature Communications, 1–14, doi:10.1038/s41467-020-16455-7 (2020).

91 Wu, G. & Scholer, H. R. Role of Oct4 in the early embryo development. Cell Regen 3, 7, doi:10.1186/2045-9769-3-7 (2014).

92 Zhou, H. et al. Generation of induced pluripotent stem cells using recombinant proteins. Cell Stem Cell 4, 381–384, doi:10.1016/j.stem.2009.04.005 (2009).

93 Hanna, L. A., Foreman, R. K., Tarasenko, I. A., Kessler, D. S. & Labosky, P. A. Requirement for Foxd3 in maintaining pluripotent cells of the early mouse embryo. Genes Dev 16, 2650–2661, doi:10.1101/gad.1020502 (2002).

94 Uchikawa, M. et al. B1 and B2 Sox gene expression during neural plate development in chicken and mouse embryos: universal versus species-dependent features. Dev Growth Differ 53, 761–771, doi:10.1111/j.1440-169X.2011.01286.x (2011).

95 Fang, Z. et al. SOX21 Ensures Rostral Forebrain Identity by Suppression of WNT8B during Neural Regionalization of Human Embryonic Stem Cells. Stem Cell Reports 13, 1038–1052, doi:10.1016/j.stemcr.2019.10.013 (2019).

96 Alerasool, N., Segal, D., Lee, H. & Taipale, M. An efficient KRAB domain for CRISPRi applications in human cells. Nat Methods 17, 1093–1096, doi:10.1038/s41592-020-0966-x (2020).

97 Horlbeck, M. A. et al. Compact and highly active next-generation libraries for CRISPR-mediated gene repression and activation. Elife 5, e19760, doi:10.7554/eLife.19760 (2016).

98 Li, G. et al. Jarid2 and PRC2, partners in regulating gene expression. Genes Dev 24, 368–380, doi:10.1101/gad.1886410 (2010).

99 Hauri, S. et al. A High-Density Map for Navigating the Human Polycomb Complexome. Cell Rep 17, 583–595, doi:10.1016/j.celrep.2016.08.096 (2016).

100 Pasini, D. et al. JARID2 regulates binding of the Polycomb repressive complex 2 to target genes in ES cells. Nature 464, 306–310, doi:10.1038/nature08788 (2010).

101 He, Y. et al. The EED protein-protein interaction inhibitor A-395 inactivates the PRC2 complex. Nat Chem Biol 13, 389–395, doi:10.1038/nchembio.2306 (2017).

102 Qi, W. et al. An allosteric PRC2 inhibitor targeting the H3K27me3 binding pocket of EED. Nat Chem Biol 13, 381–388, doi:10.1038/nchembio.2304 (2017).

103 Konze, K. D. et al. An orally bioavailable chemical probe of the Lysine Methyltransferases EZH2 and EZH1. ACS Chem Biol 8, 1324–1334, doi:10.1021/cb400133j (2013).

104 Papillon, J. P. N. et al. Discovery of Orally Active Inhibitors of Brahma Homolog (BRM)/SMARCA2 ATPase Activity for the Treatment of Brahma Related Gene 1 (BRG1)/SMARCA4-Mutant Cancers. J Med Chem 61, 10155–10172, doi:10.1021/acs.jmedchem.8b01318 (2018).

105 Farnaby, W. et al. BAF complex vulnerabilities in cancer demonstrated via structure-based PROTAC design. Nat Chem Biol 15, 672–680, doi:10.1038/s41589-019-0294-6 (2019).

106 Skene, P. J. & Henikoff, S. An efficient targeted nuclease strategy for high-resolution mapping of DNA binding sites. Elife 6, doi:10.7554/eLife.21856 (2017).

107 Yan, J. et al. Discovery of NANOG enhancers and their essential roles in self-renewal and differentiation in human embryonic stem cells. Stem Cell Reports 20, 102511, doi:10.1016/j.stemcr.2025.102511 (2025).

108 Hojfeldt, J. W. et al. Non-core Subunits of the PRC2 Complex Are Collectively Required for Its Target-Site Specificity. Mol Cell 76, 423–436 e423, doi:10.1016/j.molcel.2019.07.031 (2019).

109 Healy, E. et al. PRC2.1 and PRC2.2 Synergize to Coordinate H3K27 Trimethylation. Mol Cell 76, 437–452 e436, doi:10.1016/j.molcel.2019.08.012 (2019).

110 Guna, A. et al. A dual sgRNA library design to probe genetic modifiers using genome-wide CRISPRi screens. BMC Genomics 24, 651, doi:10.1186/s12864-023-09754-y (2023).

111 Petracovici, A. & Bonasio, R. Distinct PRC2 subunits regulate maintenance and establishment of Polycomb repression during differentiation. Mol Cell 81, 2625–2639 e2625, doi:10.1016/j.molcel.2021.03.038 (2021).

112 Loh, C. H., van Genesen, S., Perino, M., Bark, M. R. & Veenstra, G. J. C. Loss of PRC2 subunits primes lineage choice during exit of pluripotency. Nat Commun 12, 6985, doi:10.1038/s41467-021-27314-4 (2021).

113 Glancy, E. et al. PRC2.1- and PRC2.2-specific accessory proteins drive recruitment of different forms of canonical PRC1. Mol Cell 83, 1393–1411 e1397, doi:10.1016/j.molcel.2023.03.018 (2023).

114 Youmans, D. T., Gooding, A. R., Dowell, R. D. & Cech, T. R. Competition between PRC2.1 and 2.2 subcomplexes regulates PRC2 chromatin occupancy in human stem cells. Mol Cell 81, 488–501 e489, doi:10.1016/j.molcel.2020.11.044 (2021).

115 Mucha, M. et al. Auto-inhibition of PRC2 by the broadly expressed long isoform of AEBP2. EMBO J 44, 6979–7020, doi:10.1038/s44318-025-00616-9 (2025).

116 Grijzenhout, A. et al. Functional analysis of AEBP2, a PRC2 Polycomb protein, reveals a Trithorax phenotype in embryonic development and in ESCs. Development 143, 2716–2723, doi:10.1242/dev.123935 (2016).

117 Replogle, J. M. et al. Combinatorial single-cell CRISPR screens by direct guide RNA capture and targeted sequencing. Nat Biotechnol 38, 954–961, doi:10.1038/s41587-020-0470-y (2020).

118 Aguilera-Castrejon, A. et al. Ex utero mouse embryogenesis from pre-gastrulation to late organogenesis. Nature 593, 119–124, doi:10.1038/s41586-021-03416-3 (2021).

119 Wolf, B. K. et al. Cooperation of chromatin remodeling SWI/SNF complex and pioneer factor AP-1 shapes 3D enhancer landscapes. Nat Struct Mol Biol 30, 10–21, doi:10.1038/s41594-022-00880-x (2023).

120 Soderberg, O. et al. Direct observation of individual endogenous protein complexes in situ by proximity ligation. Nat Methods 3, 995–1000, doi:10.1038/nmeth947 (2006).

121 Ho, L. et al. esBAF facilitates pluripotency by conditioning the genome for LIF/STAT3 signalling and by regulating polycomb function. Nat Cell Biol 13, 903–913, doi:10.1038/ncb2285 (2011).

122 Weber, C. M. et al. mSWI/SNF promotes Polycomb repression both directly and through genome-wide redistribution. Nat Struct Mol Biol 28, 501–511, doi:10.1038/s41594-021-00604-7 (2021).

123 Wang, J. et al. BRG1 programs PRC2-complex repression and controls oligodendrocyte differentiation and remyelination. J Cell Biol 223, doi:10.1083/jcb.202310143 (2024).

124 Wutz, A. Gene silencing in X-chromosome inactivation: advances in understanding facultative heterochromatin formation. Nat Rev Genet 12, 542–553, doi:10.1038/nrg3035 (2011).

125 Rusche, L. N., Kirchmaier, A. L. & Rine, J. The establishment, inheritance, and function of silenced chromatin in Saccharomyces cerevisiae. Annu Rev Biochem 72, 481–516, doi:10.1146/annurev.biochem.72.121801.161547 (2003).

126 Boyer, L. A. et al. Polycomb complexes repress developmental regulators in murine embryonic stem cells. Nature 441, 349–353, doi:10.1038/nature04733 (2006).

127 Lee, T. I. et al. Control of developmental regulators by Polycomb in human embryonic stem cells. Cell 125, 301–313, doi:10.1016/j.cell.2006.02.043 (2006).

128 Riising, E. M. et al. Gene silencing triggers polycomb repressive complex 2 recruitment to CpG islands genome wide. Mol Cell 55, 347–360, doi:10.1016/j.molcel.2014.06.005 (2014).

129 Kasinath, V. et al. Structures of human PRC2 with its cofactors AEBP2 and JARID2. Science 359, 940–944, doi:10.1126/science.aar5700 (2018).

130 Sanulli, S. et al. Jarid2 Methylation via the PRC2 Complex Regulates H3K27me3 Deposition during Cell Differentiation. Mol Cell 57, 769–783, doi:10.1016/j.molcel.2014.12.020 (2015).

131 Ge, E. J., Jani, K. S., Diehl, K. L., Muller, M. M. & Muir, T. W. Nucleation and Propagation of Heterochromatin by the Histone Methyltransferase PRC2: Geometric Constraints and Impact of the Regulatory Subunit JARID2. J Am Chem Soc 141, 15029–15039, doi:10.1021/jacs.9b02321 (2019).

132 Langer, L. F., Ward, J. M. & Archer, T. K. Tumor suppressor SMARCB1 suppresses super-enhancers to govern hESC lineage determination. Elife 8, doi:10.7554/eLife.45672 (2019).

133 Keniry, A. et al. BAF complex-mediated chromatin relaxation is required for establishment of X chromosome inactivation. Nat Commun 13, 1658, doi:10.1038/s41467-022-29333-1 (2022).

134 Grossi, E. et al. The SWI/SNF PBAF complex facilitates REST occupancy at repressive chromatin. Mol Cell, doi:10.1016/j.molcel.2025.03.026 (2025).

135 Ooi, L., Belyaev, N. D., Miyake, K., Wood, I. C. & Buckley, N. J. BRG1 chromatin remodeling activity is required for efficient chromatin binding by repressor element 1-silencing transcription factor (REST) and facilitates REST-mediated repression. J Biol Chem 281, 38974–38980, doi:10.1074/jbc.M605370200 (2006).

136 Wilson, B. G. et al. Epigenetic antagonism between polycomb and SWI/SNF complexes during oncogenic transformation. Cancer Cell 18, 316–328, doi:10.1016/j.ccr.2010.09.006 (2010).

137 Jegu, T. et al. Xist RNA antagonizes the SWI/SNF chromatin remodeler BRG1 on the inactive X chromosome. Nat Struct Mol Biol 26, 96–109, doi:10.1038/s41594-018-0176-8 (2019).

138 Graf, T. & Enver, T. Forcing cells to change lineages. Nature 462, 587–594 (2009).

139 Blau, H. M. & Baltimore, D. Differentiation requires continuous regulation. J Cell Biol 112, 781–783, doi:10.1083/jcb.112.5.781 (1991).

140 Hota, S. K. et al. Brahma safeguards canalization of cardiac mesoderm differentiation. Nature 602, 129–134, doi:10.1038/s41586-021-04336-y (2022).

141 Cheloufi, S. et al. The histone chaperone CAF-1 safeguards somatic cell identity. Nature 528, 218–224, doi:10.1038/nature15749 (2015).

142 Tursun, B., Patel, T., Kratsios, P. & Hobert, O. Direct conversion of C. elegans germ cells into specific neuron types. Science 331, 304–308, doi:10.1126/science.1199082 (2011).

143 Agrawal, A., Ali, A. & Boyd, S. Minimum-Distortion Embedding. Foundations and Trends in Machine Learning 14, 211–378, doi:10.1561/2200000090 (2021).

144 DepMap, B. DepMap Public 25Q3. (2025).

145 Mashtalir, N. et al. A Structural Model of the Endogenous Human BAF Complex Informs Disease Mechanisms. Cell 183, 802–817 e824, doi:10.1016/j.cell.2020.09.051 (2020).

146 Tirosh, I. et al. Dissecting the multicellular ecosystem of metastatic melanoma by single-cell RNA-seq. Science 352, 189–196, doi:10.1126/science.aad0501 (2016).

147 Thomson, J. A. et al. Embryonic stem cell lines derived from human blastocysts. Science 282, 1145–1147 (1998).

148 Loh, K. M. et al. Protocol for efficient generation of human artery and vein endothelial cells from pluripotent stem cells. STAR Protoc 6, 103494, doi:10.1016/j.xpro.2024.103494 (2025).

149 Ang, L. et al. A roadmap for human liver differentiation from pluripotent stem cells. Cell Reports 22, 2190–2205 (2018).

150 Ang, L. T. et al. Generating human artery and vein cells from pluripotent stem cells highlights the arterial tropism of Nipah and Hendra viruses. Cell 185, 2523–2541.e2530, doi:10.1016/j.cell.2022.05.024 (2022).

151 Fowler, J. L. et al. Lineage-tracing hematopoietic stem cell origins in vivo to efficiently make human HLF+ HOXA+ hematopoietic progenitors from pluripotent stem cells. Dev Cell 59, 1110–1131.e1122, doi:10.1016/j.devcel.2024.03.003 (2024).

152 Wolf, F. A., Angerer, P. & Theis, F. J. SCANPY: large-scale single-cell gene expression data analysis. Genome Biol 19, 15, doi:10.1186/s13059-017-1382-0 (2018).

153 Wolock, S. L., Lopez, R. & Klein, A. M. Scrublet: Computational Identification of Cell Doublets in Single-Cell Transcriptomic Data. Cell Syst 8, 281–291 e289, doi:10.1016/j.cels.2018.11.005 (2019).

154 Korsunsky, I. et al. Fast, sensitive and accurate integration of single-cell data with Harmony. Nat Methods 16, 1289–1296, doi:10.1038/s41592-019-0619-0 (2019).

155 Boyd, A. A. a. A. A. a. S. Minimum-Distortion Embedding. Foundations and Trends® in Machine Learning 14, 211–378, doi:10.1561/2200000090 (2021).

156 Bolger, A. M., Lohse, M. & Usadel, B. Trimmomatic: a flexible trimmer for Illumina sequence data. Bioinformatics 30, 2114–2120, doi:10.1093/bioinformatics/btu170 (2014).

157 Langmead, B. & Salzberg, S. L. Fast gapped-read alignment with Bowtie 2. Nature Methods 9, 357–359, doi:10.1038/nmeth.1923 (2012).

158 Li, H. et al. The Sequence Alignment/Map format and SAMtools. Bioinformatics 25, 2078–2079, doi:10.1093/bioinformatics/btp352 (2009).

159 Quinlan, A. R. & Hall, I. M. BEDTools: a flexible suite of utilities for comparing genomic features. Bioinformatics 26, 841–842, doi:10.1093/bioinformatics/btq033 (2010).

160 Zhang, Y. et al. Model-based analysis of ChIP-Seq (MACS). Genome Biol 9, R137, doi:10.1186/gb-2008-9-9-r137 (2008).

161 Thorvaldsdottir, H., Robinson, J. T. & Mesirov, J. P. Integrative Genomics Viewer (IGV): high-performance genomics data visualization and exploration. Brief Bioinform 14, 178–192, doi:10.1093/bib/bbs017 (2013).

162 Gu, Z., Eils, R., Schlesner, M. & Ishaque, N. EnrichedHeatmap: an R/Bioconductor package for comprehensive visualization of genomic signal associations. BMC Genomics 19, 234, doi:10.1186/s12864-018-4625-x (2018).

163 Gu, Z., Eils, R. & Schlesner, M. Complex heatmaps reveal patterns and correlations in multidimensional genomic data. Bioinformatics 32, 2847–2849, doi:10.1093/bioinformatics/btw313 (2016).

164 Horlbeck, M. A. et al. Compact and highly active next-generation libraries for CRISPR-mediated gene repression and activation. Elife 5, doi:10.7554/eLife.19760 (2016).

165 International Stem Cell Initiative et al. Characterization of human embryonic stem cell lines by the International Stem Cell Initiative. Nat Biotechnol 25, 803–816 (2007).

166 Chia, N.-Y. et al. A genome-wide RNAi screen reveals determinants of human embryonic stem cell identity. Nature 468, 316–320 (2010).

167 International Stem Cell Initiative. Assessment of established techniques to determine developmental and malignant potential of human pluripotent stem cells. Nat Commun 9, 1925, doi:10.1038/s41467-018-04011-3 (2018).

168 Takahashi, M., Makino, S., Kikkawa, T. & Osumi, N. Preparation of Rat Serum Suitable for Mammalian Whole Embryo Culture. Vol. 90 (1940–087X, 2014).

169 Rappsilber, J., Ishihama, Y. & Mann, M. Stop and go extraction tips for matrix-assisted laser desorption/ionization, nanoelectrospray, and LC/MS sample pretreatment in proteomics. Anal Chem 75, 663–670, doi:10.1021/ac026117i (2003).

170 Peng, J. & Gygi, S. P. Proteomics: the move to mixtures. J Mass Spectrom 36, 1083–1091, doi:10.1002/jms.229 (2001).

171 Eng, J. K., McCormack, A. L. & Yates, J. R. An approach to correlate tandem mass spectral data of peptides with amino acid sequences in a protein database. J Am Soc Mass Spectrom 5, 976–989, doi:10.1016/1044-0305(94)80016-2 (1994).

172 Schindelin, J. et al. Fiji: an open-source platform for biological-image analysis. Nat Methods 9, 676–682, doi:10.1038/nmeth.2019 (2012).

173 Andrews, S. FastQC: A Quality Control Tool for High Throughput Sequence Data, <http://www.bioinformatics.babraham.ac.uk/projects/fastqc/> (2010).

174 Krueger, F. Trim Galore, <https://www.bioinformatics.babraham.ac.uk/projects/trim_galore/> (2012).

175 Love, M. I., Huber, W. & Anders, S. Moderated estimation of fold change and dispersion for RNA-seq data with DESeq2. Genome Biology 15, 550, doi:10.1186/s13059-014-0550-8 (2014).

